# TenQSP: verified, differentiable, structured-population PDE models for pharmacometrics and quantitative systems pharmacology

**DOI:** 10.64898/2026.11.25.769345

**Authors:** Dongwoo Chae

## Abstract

Many pharmacometric and quantitative systems pharmacology (QSP) models contain quantities distributed over one or more attributes, such as time since an event, tissue position or phenotype, rather than held in a well-mixed compartment. Because established population-modeling software does not solve partial differential equations (PDEs) directly, such structure is approximated by transit-compartment chains or discretized by hand. We present TenQSP, an open-source Python library in which these models are written directly as PDEs. Each population is a tensor with one continuous or categorical dimension per axis, coupled to compartments and dosing events. TenQSP discretizes it by conservative finite volumes, states the numerical assumption behind each term, tracks mass balance, and computes derivatives with respect to parameters, dose amounts and times by automatic differentiation. Its companion, TenQSP-fit, fits individual and population models to NONMEM-formatted data. In 12 reference models, TenQSP passed all 78 checks against closed forms, published ODE models and mass balance. A chain of N transit compartments is exactly a first-order upwind discretization of transport, so N fixes the delay’s dispersion; in simulated absorption data, fixed chains overestimated the total delay by up to 39%, whereas estimating the dispersion recovered it. At fixed parameters, the eclipse-duration distribution changed an influenza model’s early viral growth rate up to 1.39-fold. Case studies represent whole-body PBPK as one organ × tissue-space tensor and a tumor spheroid over depth × resistance. By making PDEs as easy to write as ODEs, TenQSP removes a constraint that software has placed on how pharmacometric models are formulated.

## Introduction

Infected cells produce virus only after an eclipse phase^1^; neutrophil precursors mature over days before release^2^; red cells have finite lifespans^3^; bacteria switch into dormant, drug-tolerant states^4^; tumor cells vary in drug tolerance^5^ and in their distance from the blood supply^6^. In each case, treating the distinguishing attribute as an axis leads to a structured-population partial differential equation (PDE), of which the McKendrick–von Foerster equation is the classic example^7^.

In pharmacometric and quantitative systems pharmacology (QSP) models, this structure is approximated with ordinary differential equations (ODEs), most often a chain of transit compartments, as in models of absorption delay^8^ and myelosuppression^2^, and wherever an observed response lags an unobserved process. A chain of N identical compartments produces an Erlang-distributed delay (the linear chain trick)^9,10^, equivalent to a lifespan model with gamma-distributed lifespans^11^, and N can itself be estimated^8^ (reviewed by Koch et al.^12^). Delay differential equations, with fixed^3^ or distributed^13^ delays, follow from an age-structured PDE integrated along its characteristics, which requires all members to advance along one axis at a common speed. A time-varying speed can be handled with a state-dependent delay^14^, but diffusion in tissue, a second attribute such as drug tolerance, or switching between states during the delay has no simple delay form.

This leaves three gaps. First, NONMEM, Monolix and nlmixr2 do not solve PDEs directly (Table 1), so the modeler must discretize a PDE into ODEs. Cheng and Li found such manual coding labor-intensive and error-prone, and showed that AI-assisted code generation with systematic verification makes spatial PDE models practical in NONMEM^15^. The resulting list of near-identical equations hides the PDE and is hard to review, including by regulators. Second, general PDE libraries discretize automatically, but none provides what a pharmacometric model needs: dosing regimens, compartments coupled to PDE states, mass-balance accounting, derivatives with respect to doses, and population estimation (Table 1). Third, the discretization is itself a modeling choice. In a hand-discretized PDE, the grid and the scheme determine how much numerical diffusion the model contains, and this is seldom reported.

**Table 1.**
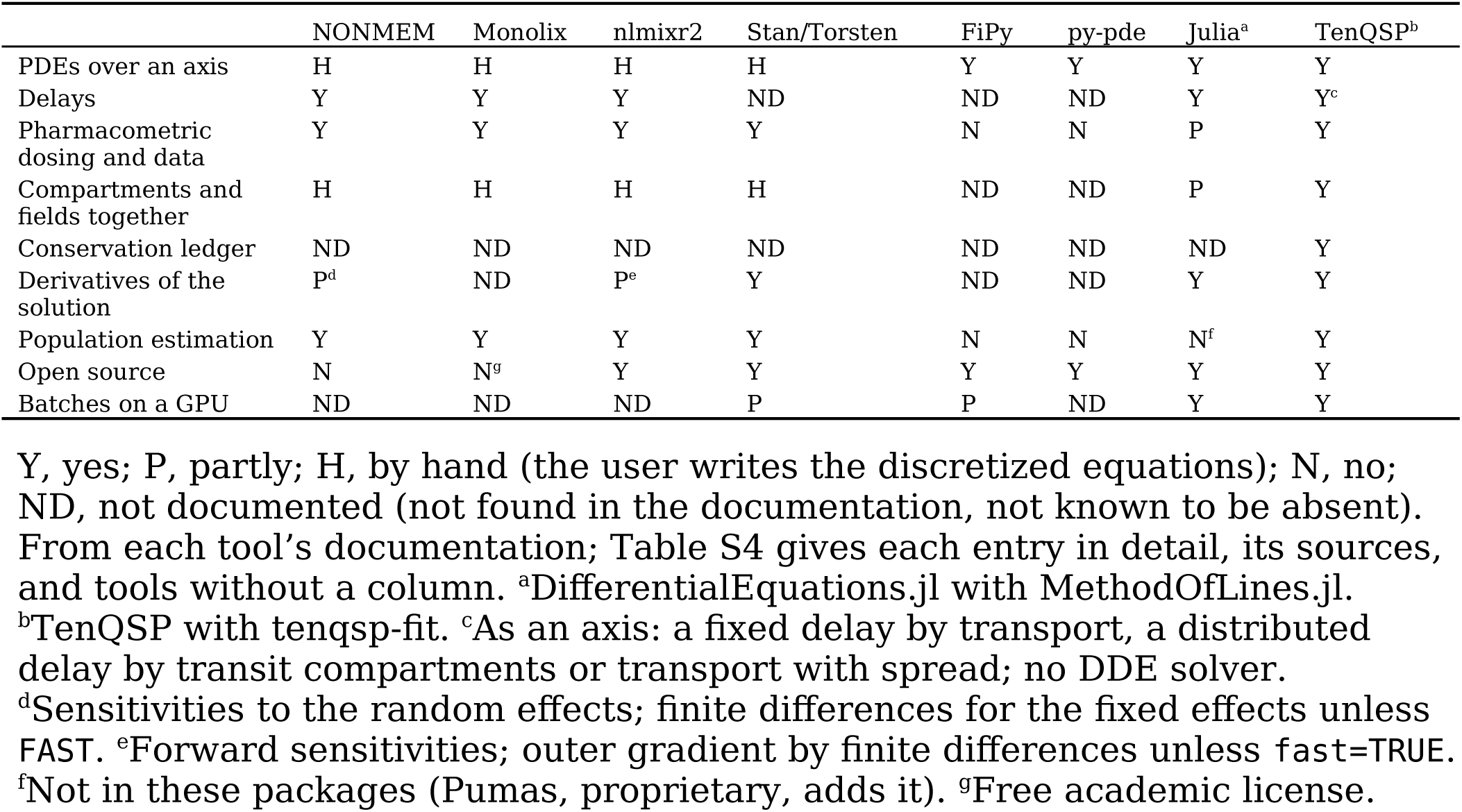
What each tool offers.

|  | NONMEM | Monolix | nlmixr2 | Stan/Torsten | FiPy | py-pde | Julia<sup>a</sup> | TenQSP<sup>b</sup> |
|---|---|---|---|---|---|---|---|---|
| PDEs over an axis | H | H | H | H | Y | Y | Y | Y |
| Delays | Y | Y | Y | ND | ND | ND | Y | Y<sup>c</sup> |
| Pharmacometric dosing and data | Y | Y | Y | Y | N | N | P | Y |
| Compartments and fields together | H | H | H | H | ND | ND | P | Y |
| Conservation ledger | ND | ND | ND | ND | ND | ND | ND | Y |
| Derivatives of the solution | P<sup>d</sup> | ND | P<sup>e</sup> | Y | ND | ND | Y | Y |
| Population estimation | Y | Y | Y | Y | N | N | N<sup>f</sup> | Y |
| Open source | N | N<sup>g</sup> | Y | Y | Y | Y | Y | Y |
| Batches on a GPU | ND | ND | ND | P | P | ND | Y | Y |

Y, yes; P, partly; H, by hand (the user writes the discretized equations); N, no; ND, not documented (not found in the documentation, not known to be absent). From each tool’s documentation; Table S4 gives each entry in detail, its sources, and tools without a column. <sup>a</sup>DifferentialEquations.jl with MethodOfLines.jl. <sup>b</sup>TenQSP with tenqsp-fit. <sup>c</sup>As an axis: a fixed delay by transport, a distributed delay by transit compartments or transport with spread; no DDE solver. <sup>d</sup>Sensitivities to the random effects; finite differences for the fixed effects unless FAST. <sup>e</sup>Forward sensitivities; outer gradient by finite differences unless fast=TRUE. <sup>f</sup>Not in these packages (Pumas, proprietary, adds it). <sup>g</sup>Free academic license.

This paper presents TenQSP (tensor QSP), an open-source Python library in which structured-population models are written as their equations and compiled into a conservative, differentiable simulator. A companion package, TenQSP-fit, fits individual and population models to NONMEM-formatted data. Each structured population is a tensor with one dimension per axis, and operators act along one dimension at a time, which keeps the Jacobian sparse and lets independent traits remain separate axes. Transit chains are a special case (a first-order upwind discretization of transport), and TenQSP reports every such discretization choice.

We first illustrate the workflow on Friberg’s myelosuppression model (Figure 1). We then show how treating a transit chain as an axis changes growth rates and parameter estimates in two familiar models (R1–R2), verify TenQSP against 12 reference models (R3), and present two case studies with more than one axis: whole-body physiologically based pharmacokinetics (PBPK) over organ × tissue space (R4) and a tumor spheroid over depth × drug resistance (R5). Performance is reported last (R6).

**Figure 1.**
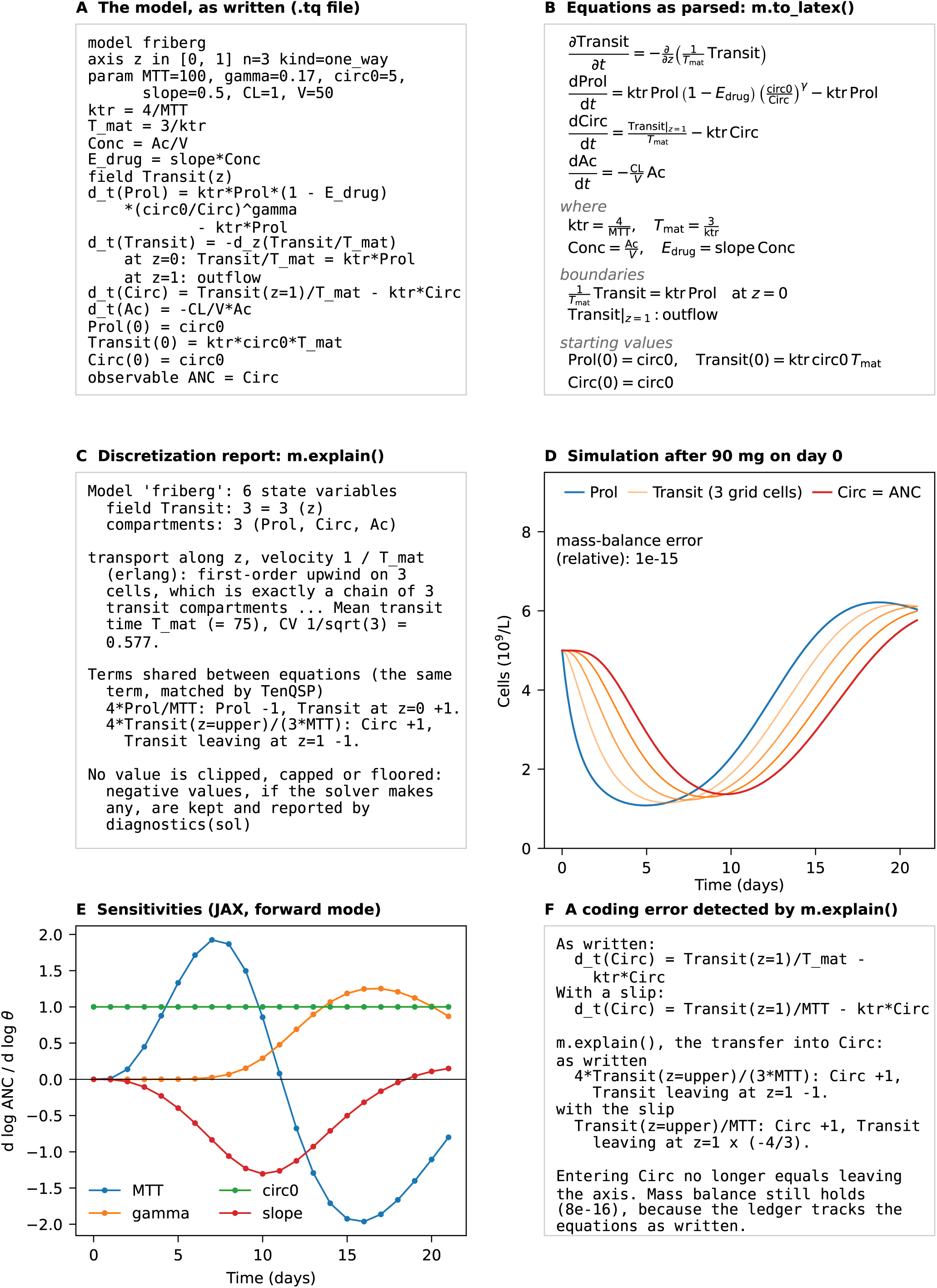
The TenQSP workflow on Friberg’s myelosuppression model. (A) The model file, with the maturation chain written as an axis z of three grid cells. (B) The equations as parsed by to_`latex()`. (C) Excerpts from `explain()`: three erlang grid cells reproduce the published chain of three transit compartments exactly. T_mat = ¾ MTT (h) is the mean time along the maturation axis; MTT also includes the proliferating compartment. (D) Simulation after a 90 mg dose: proliferating cells, the three maturation grid cells and circulating neutrophils, with the relative mass-balance error. (E) Relative sensitivities of the neutrophil count to four parameters (JAX, forward mode, accurate to the solver tolerance). (F) A coding error: with the neutrophil inflow divided by MTT instead of T_mat, `explain()` reports that the term entering Circ leaves the axis with a factor of −4/3, so the transfer no longer conserves cells. Mass balance still holds, because the ledger tracks the equations as written. The population fit of this model is shown in Figure 3E–F.

## Methods

### Model class and notation

A TenQSP model consists of **fields** and **compartments**. A field is a density over one or more **axes**, either continuous (an interval divided into grid cells, e.g., age, maturation, depth or a trait level) or categorical (a finite set of labels, e.g., organs, tissue spaces or phenotypes), and a compartment is an ordinary state. Equations may contain transport and diffusion along continuous axes, reactions and hazards applied pointwise, and transitions between categories given by a rate matrix. Boundary conditions, integrals of a field over its axes, and doses couple fields to compartments. Axes may be planar, cylindrical or spherical (Supplement S1).

Models are written in a plain-text notation (.tq files; Figure 1A) or with an equivalent Python interface. The notation follows printed equations: Friberg’s maturation is `d_t(Transit) = -d_z(Transit/T_mat)`, with its boundary condition (`at z=0: Transit/T_mat = ktr*Prol`) beneath. The user writes no fluxes or stencils. `to_latex()` prints the equations TenQSP has read (Figure 1B), `explain()` describes how each term is discretized (Figure 1C), and `validate()` reports structural problems before anything is solved.

### Discretization and the transit-chain equivalence

Continuous axes are discretized by conservative finite volumes^16^. The change in the amount in each grid cell equals the net flux through its faces, and boundary conditions enter as face fluxes. For transport, the user chooses one of two upwind schemes: `erlang`, a first-order scheme whose numerical dispersion is part of the model, or `sharp`, a second-order MUSCL scheme with the van Leer limiter, which keeps numerical dispersion as small as the grid allows. A conservation ledger integrates, alongside the states, what entered, left, was created or was destroyed in every field and compartment (Supplement S2–S3).

With constant velocity v on an interval of length L divided into N grid cells, first-order upwinding gives, for the amount *U_i_* in cell i, *d U_i_*/ *dt* =*k* ( *U_i_*_−1_−*U_i_*) with k = Nv/L. This is exactly a chain of N transit compartments with rate constant k, whose residence time is Erlang-distributed with mean L/v and coefficient of variation (CV) 1/√N. Without physical dispersion, N therefore sets the variability of the transit time, and refining the grid changes the model, as `explain()` notes whenever `erlang` is used. With physical dispersion, or with `sharp`, the discretization converges to the PDE as the grid is refined (Supplement S2).

### Solution, derivatives and estimation

Systems are integrated with SciPy’s variable-order BDF/NDF method^17^ or a JAX port of the same algorithm, restarting at each dosing event. The sparsity pattern of the Jacobian is derived from the model structure, and the Jacobian is computed by colored forward-mode passes^18^. Negative values are reported without clipping unless the user declares an extinction threshold. The JAX backend^19^ differentiates the discretized solver with respect to parameters, dose amounts and dose times. Forward mode integrates the sensitivity equations with the states, accurate to the solver tolerance, whereas reverse mode replays a recorded run and so differentiates the computed solution itself. The mode is chosen by the number of inputs (Supplement S4).

From NONMEM-formatted data, TenQSP-fit estimates individual parameters by maximum likelihood and population parameters by first-order conditional estimation with interaction (FOCE-I), or samples the Bayesian posterior with the no-U-turn sampler^20^, using gradients from the solver. Observations below the limit of quantification are handled with the M3 method^21^. Each fit reports standard errors and diagnostic checks (agreement across starting points, parameters near bounds, the change in −2LL at a 100-fold tighter solver tolerance, and the gradient against central differences), with profile likelihoods on request. The 180 chain fits in R2 omitted the tolerance and gradient checks. For a simulated Friberg study, FOCE-I estimates agreed with NONMEM 7.6 within 0.06% and standard errors within 6% (Supplement S7, Table S1).

### Verification and analyses

Each of TenQSP’s 12 reference models (its tutorials) is checked against an independent reference (a closed-form solution, a published ODE model coded by hand, a characteristic equation, or conservation) within a stated tolerance. Where the reference is approached by grid refinement, the observed order of convergence is estimated from three or more grids (two in one case; Supplement S5).

**R1.** The influenza model of Baccam et al.^1^ describes target cells T, infected cells in the eclipse phase, productively infected cells I and virus V. With the eclipse written as an axis a (time since infection), the model reads

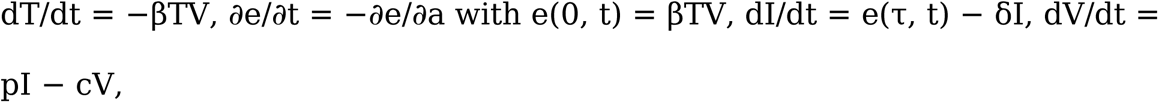

where e is the density of eclipse-phase cells over time since infection and τ = 6 h is the mean eclipse duration. A single grid cell on the axis reproduces the published model (an exponentially distributed eclipse). N grid cells give an Erlang distribution with the same mean, and a fine sharp grid (200 grid cells here) approaches a fixed delay. An infection grows only if R₀ = pβT₀/(cδ) > 1, that is, T₀ > T* = cδ/(pβ). With Baccam’s estimates (T₀ = 4 × 10⁸ cells), R₀ ≈ 22. Early growth rates r were computed from the characteristic equation of the linearized model, (r + c)(r + δ) = pβT₀ L(r), where L is the Laplace transform of the eclipse-duration distribution (Supplement S6); from the leading eigenvalue of TenQSP’s Jacobian at the infection-free state; and from the slope of log V in simulations. The same equation gives the R₀ implied by an observed growth rate.

**R2.** Twenty studies were simulated from a transit-absorption model in which the delay is transport with dispersion, giving a transit time with mean 1.5 h, CV 0.20 and a longer right tail than an Erlang distribution with the same CV (ka = 3 h⁻¹, CL = 3 L/h, V = 30 L). Each study has 12 subjects sampled at 11 times from 15 min to 24 h, with combined residual error. Concentrations below 0.05 mg/L were reported as below the limit of quantification and handled by the M3 method (Supplement S7). All subjects share the true parameters, so that the experiment isolates the structural error of the chain. Each study was fitted as pooled data by maximum likelihood with chains of 3 to 60 compartments and, as a positive control, with the true structure (transport with an estimated dispersion). The public theophylline data (12 subjects)^22^ were fitted by FOCE-I with first-order absorption, chains of 1 to 20 compartments, or transport with an estimated dispersion. Friberg’s model, with maturation as an axis of 3 `erlang` grid cells, was fitted by FOCE-I to 20 simulated patients at 60, 90 and 120 mg.

### Software and availability

TenQSP 0.9.1^23^ and TenQSP-fit 0.3.0^24^ are open source (Apache-2.0) and tested on Linux, macOS and Windows. Every figure and table can be regenerated from the `tenqsp-paper` repository^25^ (Supplement S10). Because only simulated or public data were used, no IRB or IACUC approval was required.

## Results

### The workflow on Friberg’s model

Figure 1A shows Friberg’s myelosuppression model^2^ with the maturation chain written as an axis of three grid cells. TenQSP prints the equations it has read (B) and explains them (C), confirming that three `erlang` grid cells reproduce the published chain exactly. In a simulation after a 90 mg dose (D), the ledger balanced to 1 × 10⁻¹⁵. Relative sensitivities of the neutrophil count (E) show that the nadir depends on the mean transit time and the drug-effect slope, and the recovery on γ. Panel F shows a coding error, the neutrophil inflow divided by the wrong time constant. The ledger still balances, because it accounts for the equations as written, but `explain()` reports that the transfer no longer conserves cells.

### R1. Transit chains as axes, and the effect of delay shape

Chains of 4 and 10 transit compartments and `erlang` axes of 4 and 10 grid cells gave concentrations that agreed to within 1 × 10⁻¹¹ mg/L in the Savic absorption model (Figure 2A). This is the linear chain trick viewed as a discretization (Methods). The same model file can then replace the chain with other delay distributions.

**Figure 2.**
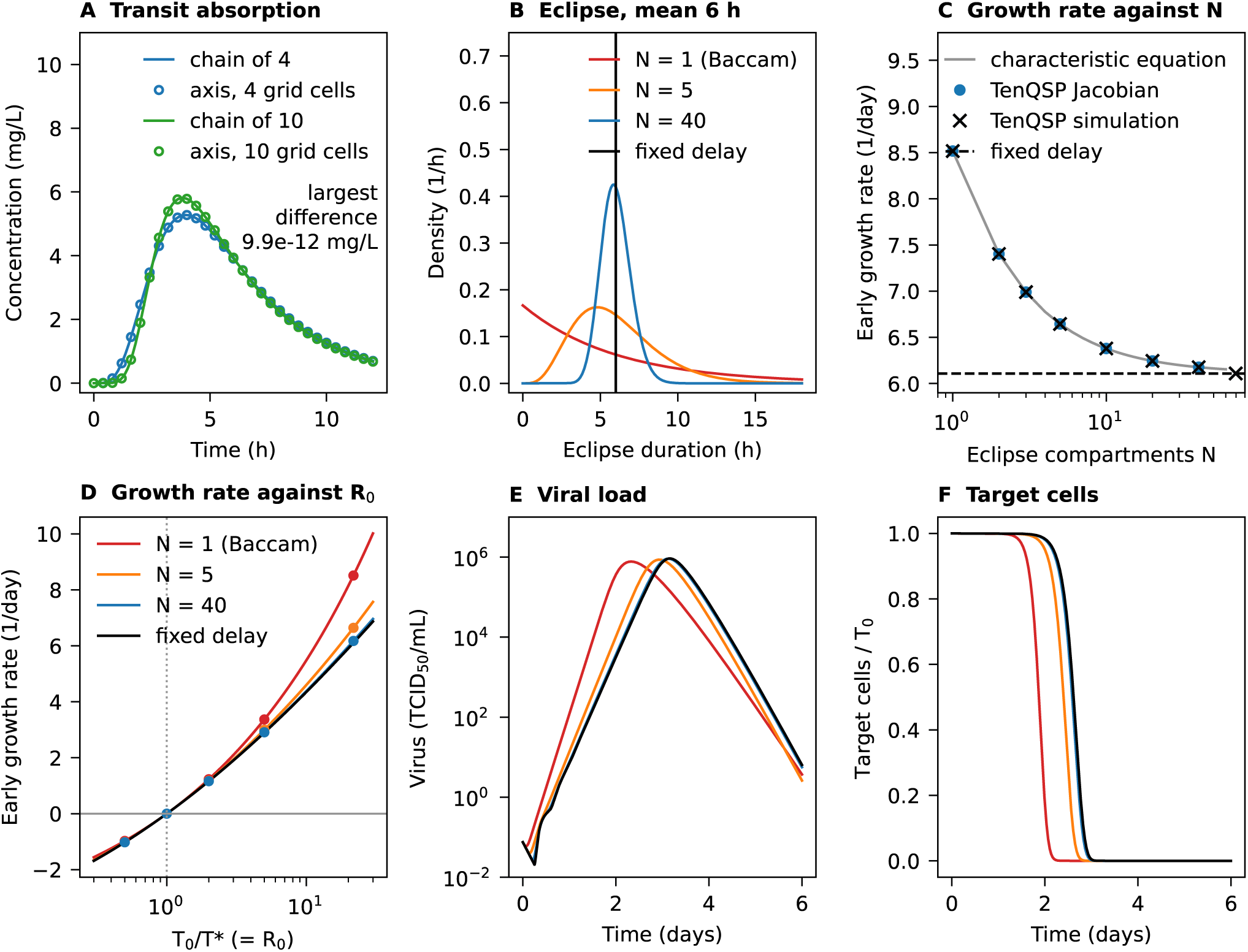
Transit chains as discretized PDEs, and the effect of their length on growth rates and thresholds. (A) Transit absorption: chains of 4 and 10 compartments (lines) and erlang axes of 4 and 10 grid cells (circles). (B) Eclipse-duration densities with a mean of 6 h: one compartment (the published influenza model of Baccam et al.^1^), 5 and 40 compartments, and a fixed delay. (C) Early viral growth rate against the number of eclipse compartments, from the characteristic equation (line), the leading eigenvalue of TenQSP’s Jacobian (dots) and simulation (crosses). The dashed line is the fixed delay, whose simulation is the cross at the right edge. (D) Growth rate against target-cell density relative to the threshold, T₀/T* (= R₀). All delay shapes cross zero at R₀ = 1. (E) Viral load and (F) target cells over time, colors as in D.

Delay shape matters whenever the delayed population drives further growth. In the influenza model at Baccam’s estimates, with a 6-h mean eclipse (Figure 2B), the early viral growth rate was 8.52 day⁻¹ with one eclipse compartment (the published model), 6.64 day⁻¹ with 5, 6.18 day⁻¹ with 40 and 6.11 day⁻¹ with a fixed delay (Figure 2C), a 1.39-fold range at the same mean eclipse duration. The characteristic equation, TenQSP’s Jacobian and the simulations agreed to within 2 × 10⁻⁵ (relative; Supplement S6). A more dispersed eclipse lets some infected cells produce virus early, and these early producers dominate the exponential phase. The viral peak came 0.8 days earlier with one compartment than with a fixed delay (Figure 2E–F).

The threshold did not depend on the shape. Plotted against T₀/T* (= R₀), the growth rates for all shapes crossed zero at R₀ = 1 (Figure 2D), because no infected cells are lost during the eclipse (Supplement S6). The shape matters instead when R₀ is inferred from data. Early viral-load data determine the growth rate, and the same growth rate (8.52 day⁻¹) implies R₀ = 22 with one eclipse compartment, 41 with 5 and 59 with a fixed delay. The critical antiviral efficacy, 1 − 1/R₀, therefore ranges from 0.954 to 0.983 depending on the assumed shape alone (c, δ and the mean eclipse duration held at their estimates, which in a fit would also move), as is known for generation intervals in epidemiology^26^ and eclipse phases in viral kinetics^27,28^. When cells die during the delay, or the delay lies within a feedback loop as in Friberg’s model, the shape also changes thresholds and stability (Supplement S6).

### R2. Chain length, parameter estimates and estimated dispersion

In 20 studies simulated from a delay that no chain matches (Methods), chains of fixed length misplaced the delay (Figure 3A–B). The total mean delay, MTT + 1/ka, where MTT is the mean transit time, was overestimated by 39% with 3 compartments and by 13% with 10, and was within 7% of the truth for chains of 15 to 60. Its split between transit and absorption, however, was not determined. With chains of 20 or fewer, ka sat at the chain’s transfer rate N/MTT in 97 of 100 fits, so that absorption became one more transit compartment. MTT ranged from 27% too long (3 compartments) to 12% too short (60), and for most chain lengths its 95% confidence interval missed the truth in every study (Supplement S7). Clearance was estimated without bias for chains of 10 or more.

**Figure 3.**
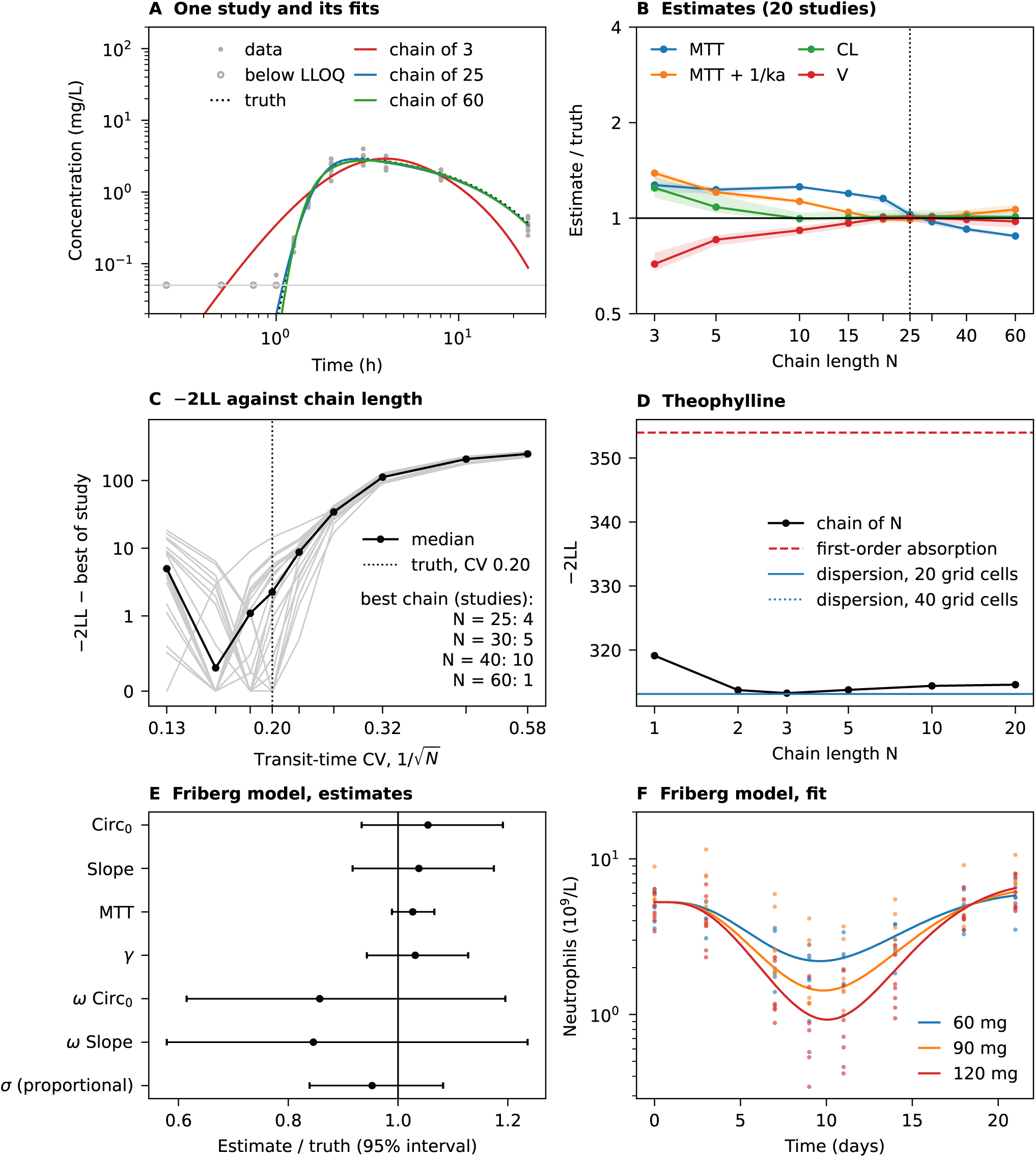
Parameter estimation. (A) One simulated transit-absorption study and its fits with chains of 3, 25 and 60 compartments (LLOQ, lower limit of quantification). (B) Median estimates relative to the truth against chain length (20 studies; bands, 10th–90th percentiles). The total delay MTT + 1/ka is shown instead of ka, which these data do not determine on its own. The dotted line marks the chain with the true CV. (C) −2LL relative to each study’s best, against the transit-time CV of the chain (gray, individual studies; black, median). (D) Theophylline data: −2LL against chain length, for first-order absorption and for transport with estimated dispersion on 20 and 40 grid cells. (E) Friberg model fitted by FOCE-I: estimates relative to the truth with 95% confidence intervals. (F) Data and typical profiles by dose.

The data could choose the chain, as Savic et al.^8^ proposed. The −2 log-likelihood (−2LL) was lowest for chains of 25 to 40 compartments in 19 of 20 studies (Figure 3C), around the true CV of 0.20, and at least 90 units higher for chains of 10 or fewer. With the delay as an axis, the same model file can instead estimate the dispersion. In this positive control, the true structure recovered the total delay (median ratio 1.01; 10th–90th percentiles 0.98–1.06), clearance and volume, but not the split between MTT and ka (ka 0.58–2.34 times the truth). Its −2LL was within 0.8 units of the best chain’s, and its 95% intervals contained the truth in 13 to 17 of 20 studies (Supplement S7). Whatever the structure, these data determine the total delay but not its components.

In the theophylline data (Figure 3D), a transit delay improved the fit substantially over first-order absorption (−2LL 313.3 with a chain of 3 vs 354.0), but chains of 2 to 20 compartments differed by less than 1.4 units. These data therefore establish that there is a delay but not its dispersion. Transport with an estimated dispersion reached the same fit without a choice of chain length (−2LL 313.1), with a transit-time CV of about 0.57 that was weakly determined (roughly 0.2–0.7). Estimates on 20 and 40 grid cells agreed within 0.7% (Supplement S7).

Structured models can also be fitted as population models. Friberg’s model, with maturation as an axis, was fitted by FOCE-I to 20 simulated patients at three dose levels (Figure 3E–F). All seven estimates were within 16% of the truth, their 95% confidence intervals contained it, and the fit required no derivative code from the user.

### R3. Verification across 12 reference models

All 78 checks across the 12 reference models met their bounds: 70 against closed forms, published ODE versions or reference solutions, and 8 of conservation-ledger closure (Figure 4; Table S2). The models range from transit absorption, myelosuppression and whole-body PBPK to HIV infection age, bacterial persisters, biofilms, phage plaques and a tumor drug-tolerance continuum (Figure S1). Exact equivalences held to solver tolerance, for example between an `erlang` axis and the published chain (2 × 10⁻¹¹ mg/L) and between the PBPK field and 29 hand-written ODEs (1.3 × 10⁻⁹, relative). Closed forms that the discretization reproduces exactly were matched to round-off and the others within their stated bounds (Table S2), and every ledger balanced to round-off. Observed orders of convergence were 1.0 for `erlang`, 1.3 to 2.6 for `sharp`, and 0.74 where the solution has a kink. In an additional check, steady diffusion with uptake in spherical and cylindrical geometry, as used in R5, converged to its closed form at second order (Supplement S5).

**Figure 4.**
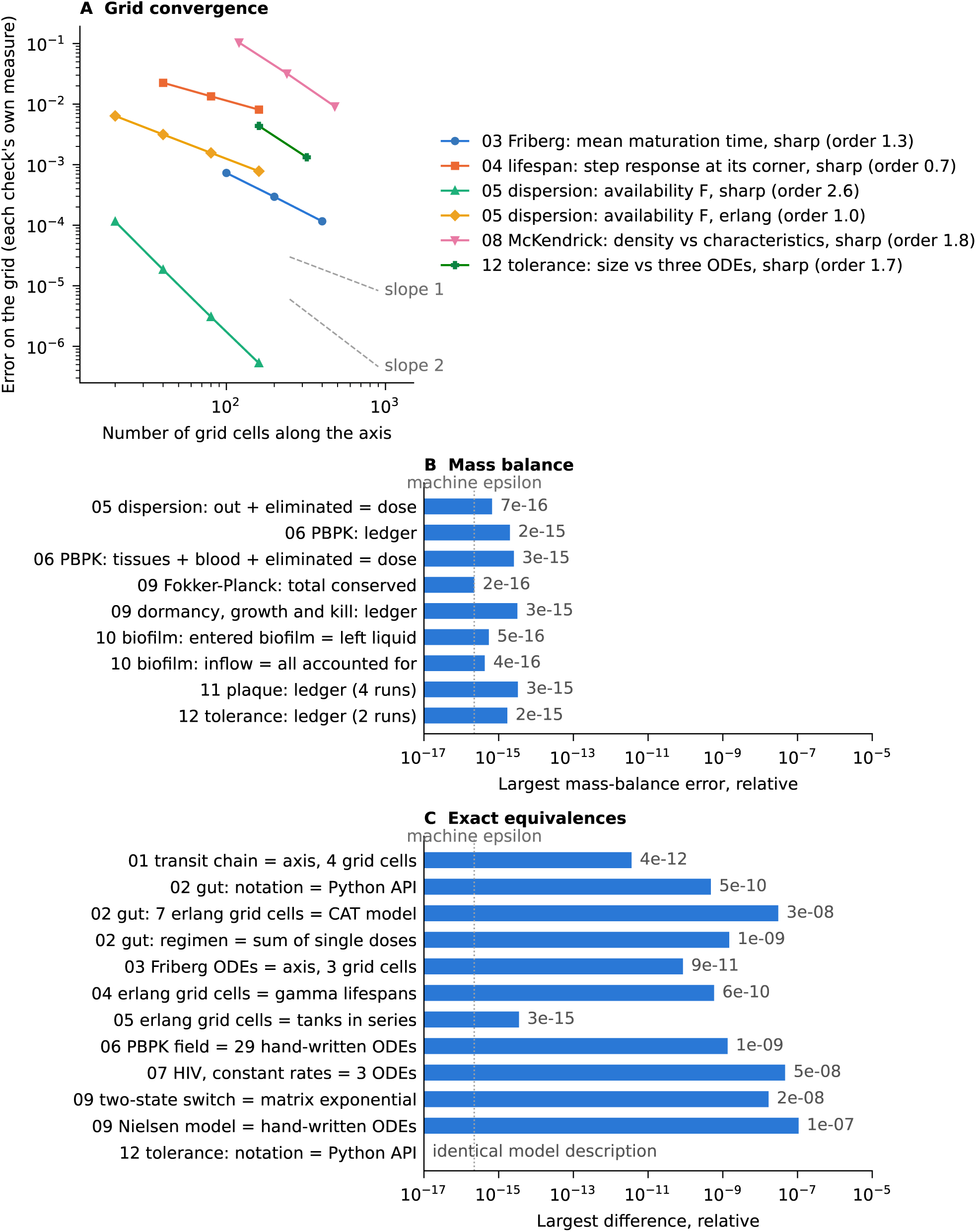
Verification across the 12 reference models. (A) Error against the number of grid cells along the axis for the six checks with a grid-convergence study, each in its own measure (for example, the error of the hepatic availability F against its closed form). Observed orders of convergence are given in the key; dashed lines show slopes 1 and 2. (B) Largest relative mass-balance error, for each conservation ledger and each other mass-balance check. (C) Largest relative difference between models that must be identical: an axis and the chain of compartments it replaces, a field and the hand-written ODEs, the notation and the Python API, and closed forms. In B and C, the dotted line marks machine epsilon, and “identical model description” marks a check with no difference. Numbers refer to the reference models (Figure S1). All 78 checks are listed in Table S2.

### R4. Whole-body PBPK as one field

A whole-body, permeability-limited PBPK model of the kind described by Jones and Rowland-Yeo^29^ has, for each of nine organs, a vascular, an interstitial and a cellular space, connected through arterial and venous blood pools. In TenQSP it is one field over two categorical axes, organ × space, with organ-indexed volumes and partition coefficients, a blood-flow graph acting on the vascular slice, and the blood pools as compartments (Figure 5A). Parameter values are illustrative. The field reproduced 29 hand-written ODEs to 1.3 × 10⁻⁹ (relative; Figure 5E). After a 100 mg intravenous dose (Figure 5B–C), the area under the curve equaled Dose/CL_H to 2.9 × 10⁻⁹. During a constant infusion, steady-state tissue-to-plasma ratios equaled the partition coefficients in the non-eliminating organs, and hepatic clearance followed the series-resistance formula over permeabilities from 3 to 1,000 L/h (Figure 5D). Adding an organ or a space changes one axis and its parameter tables rather than a block of equations.

**Figure 5.**
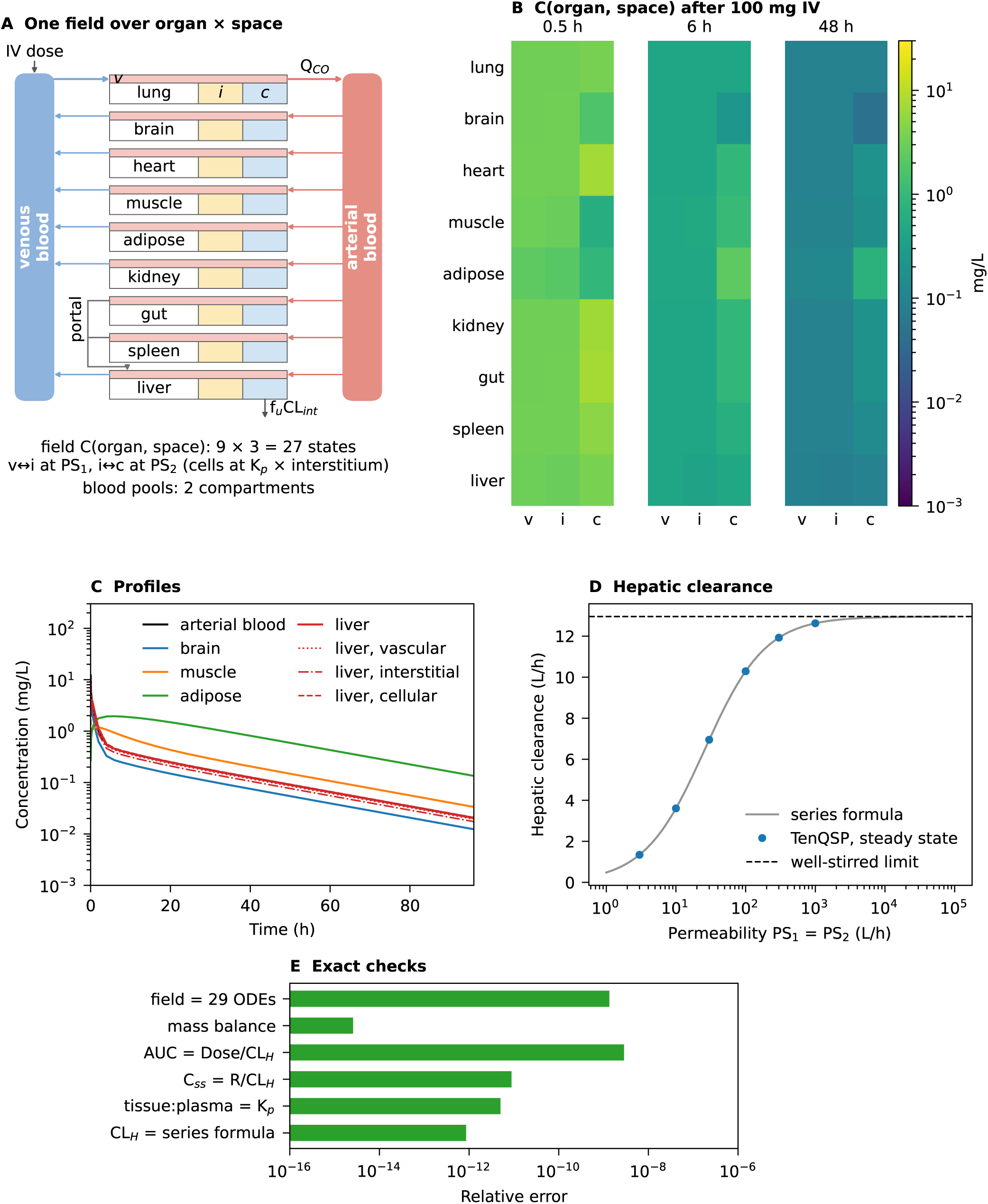
Whole-body PBPK as one field. (A) Structure: nine organs × three spaces (vascular, interstitial, cellular), blood flows and blood pools. (B) Concentration (mg/L) in each organ and space at 0.5, 6 and 48 h after 100 mg IV. (C) Concentration–time profiles after the same dose. (D) Hepatic clearance against membrane permeability at steady state during a constant infusion: TenQSP and the series formula, approaching the well-stirred limit. (E) Checks against closed forms and the hand-written ODEs (relative error). The steady-state checks (C_ss, tissue:plasma ratio) use the infusion.

### R5. Drug penetration and resistance in a tumor spheroid

Lorz et al.^6^ described tumor cells by a density over the distance from the spheroid’s center and a resistance level, with nutrient and drugs diffusing in from the surface. TenQSP reproduced the published (planar) nutrient and drug profiles and the resistance level selected at each depth (Supplement S8). The dimensionless model was then extended with spherical geometry, a dosed plasma compartment that sets the drug level at the surface, a saturable kill, and a separate time scale for drug penetration, giving a field over depth × resistance (40 × 100 grid cells) with 4,122 states. A constant infusion and boluses every 7 or every 21 time units were compared at the same average plasma exposure.

With a linear kill, only the average exposure mattered. Every schedule drove the tumor far below one cell (Figure 6A, dashed lines) before highly resistant cells regrew (see below). With a saturable kill (EC50 = 4), the schedules differed (Figure 6A–C). The infusion shrank the tumor most (lowest burden 2.3 × 10⁻⁷) and selected the most resistant cells (mean resistance 0.84 at the end), whereas a bolus every 21 units shrank it least (6.6 × 10⁻³) and kept resistance lowest (0.71). After a bolus every 21, the core was less dense and more resistant than the rim (Figure 6D), and this gradient in resistance was steeper with slow drug penetration and with the longer dosing interval (Figure 6E). Without depth, the ranking of the schedules was preserved, but the mean density at the end was 1.6- to 3.3-fold higher (EC50 = 4). Cells in the nutrient-poor core divide slowly, so the core holds fewer cells instead of acting as a sanctuary. Rankings were unchanged on grids from 20 × 50 to 80 × 200 cells (Supplement S8).

**Figure 6.**
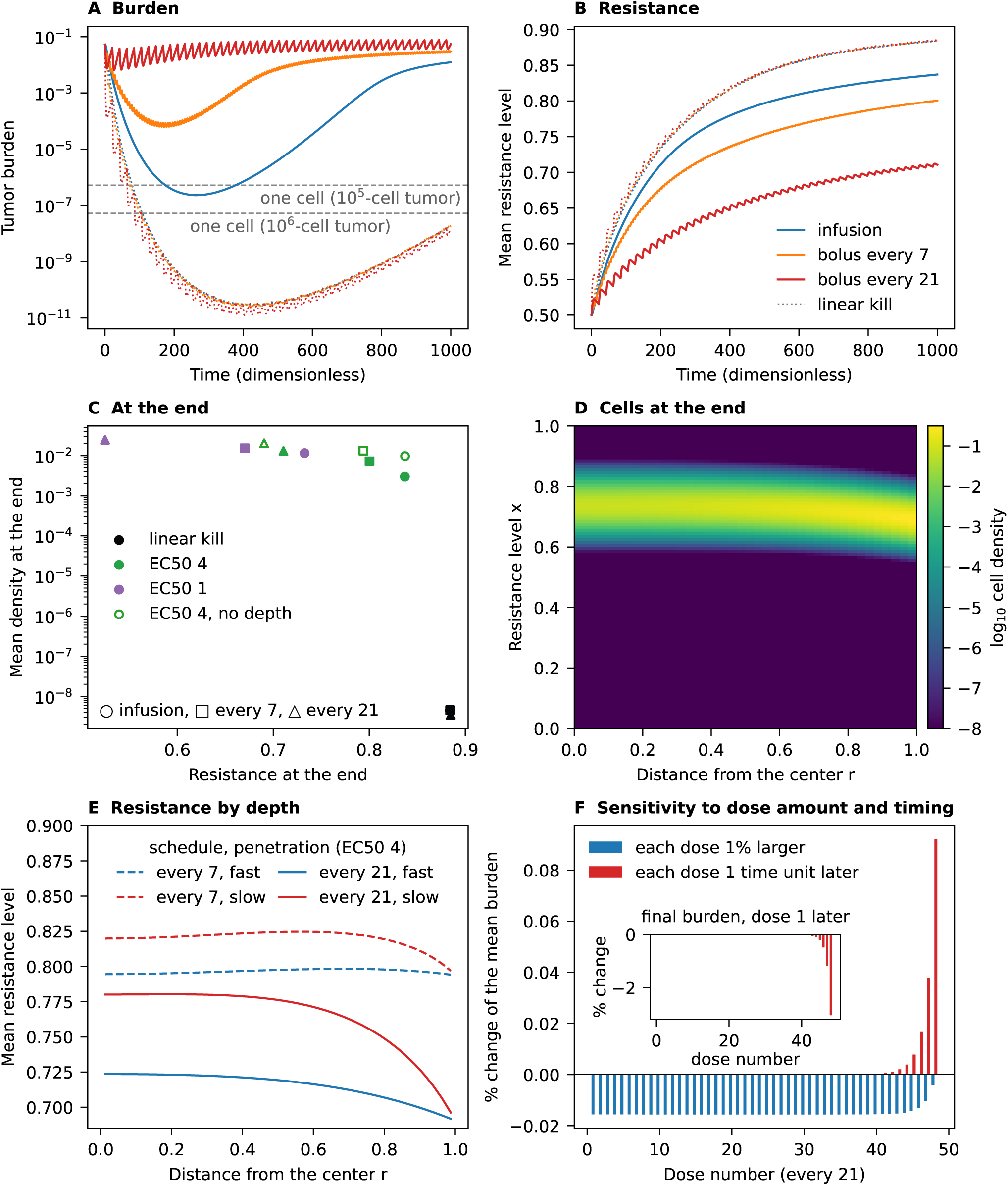
A tumor spheroid over depth × resistance. (A) Tumor burden and (B) mean resistance over time for an infusion and boluses every 7 and every 21 time units at the same average exposure (solid, saturable kill with EC50 = 4; dotted, linear kill; dashed in A, one cell in spheroids of 10⁵ and 10⁶ cells). (C) Mean density against mean resistance at the end, for each schedule and kill (linear; saturable with EC50 = 4 or 1). Filled symbols show the full model, as its amount divided by the volume of the unit sphere; open symbols show the model without depth. (D) Cell density over depth × resistance at the end (bolus every 21, EC50 = 4). (E) Mean resistance by depth at the end, for fast and slow drug penetration (EC50 = 4). (F) Reverse-mode derivatives of the mean burden with respect to each dose’s amount and time (bolus every 21, EC50 = 4), shown as the % change for a dose 1% larger or 1 time unit later. Inset: the same for the burden at the end with respect to dose times.

Because the model is continuous and has no mutation, the cells that regrew after the deepest responses were present at the start only as fractions of a cell, in the tails of the initial profile. Counting whole cells instead (spheroids of 10⁵ and 10⁶ cells; tails below one cell removed, and the tumor set to zero below one cell; Supplement S8), every schedule eradicated the tumor with the linear kill, as did the infusion with EC50 = 4, so their regrowth in Figure 6A is an artifact. The ranking of the schedules with each saturable kill held, as did the infusion’s selection of the most resistant cells with EC50 = 1.

The derivatives of the mean and final burden with respect to the amounts and times of all 48 doses came from one reverse-mode computation (23 min; Figure 6F). On a coarser grid they agreed with finite differences to a median of 2.5 × 10⁻⁵ (Supplement S8). The burden at the end depended on the timing of the last six doses only. These findings agree with known principles, here in one model with plasma pharmacokinetics: maximal killing selects resistance when it does not eradicate^30,31^, spatial gradients create niches with different phenotypes^32^, and optimal schedules for related non-spatial models have been derived analytically^33^.

### R6. Performance

On a 64-thread workstation (Supplement S9), small pharmacometric models solved in 0.01–0.05 s after a one-time compilation of 1–2 s. A gradient cost at most four solves, except with the `sharp` scheme (15 solves; Table S3). The tumor spheroid took 7 s with 282 states, 87 s with 4,122 and 12 min with 16,242 (SciPy backend). On a GPU, batched virtual populations of 1,024 parameter sets of the Friberg and PBPK models cost 26- to 39-fold less per set than single calls on one CPU core (Figure S4).

## Discussion

TenQSP lets structured-population models be written as their equations and then dosed, checked, differentiated and fitted like any pharmacometric model. Most axes in the reference models are attributes of cells or drug, not space, and continuous and categorical axes combine in one model (depth × resistance, organ × tissue space). Because a transit chain is an `erlang` axis, an existing chain model can be moved over unchanged and then extended with a sharper scheme, an estimated dispersion or a second attribute. That a chain’s length sets the spread of the delay is known^8,9,11^, but its consequences for growth rates, inferred thresholds and estimates (R1–R2) are easy to overlook. We recommend reporting the chain length as a modeling choice and choosing it by likelihood when the data inform it.

A chain suffices when the delay’s dispersion is Erlang-like or irrelevant to the question, as for many absorption delays. A structured model is needed when the structure has two or more dimensions (depth × resistance), when rates depend on the attribute in ways a chain of identical compartments cannot express (age-dependent production with renewal at age zero, for example), or when the question concerns the distribution itself, such as the resistance profile across a tumor.

Modeling software shapes which models are written. With ODE solvers, structure along an attribute has usually become a transit chain, often by default rather than by design. The same holds as AI assistants write more model code: given NONMEM, an assistant discretizes a PDE by hand^15^, and the result is only as reliable as the checks that follow, which Cheng and Li list as stencil, boundary-condition, mass-balance and grid-dependence checks^15^. TenQSP derives stencils and boundary terms from the equations as written and tracks mass balance in every run, leaving accuracy to the convergence checks.

NONMEM, Monolix and nlmixr2 remain the reference for population estimation (Table 1). PDEs can be run in NONMEM by writing the discretized equations explicitly, from templates or with AI assistance^15^, and an extension of Monolix’s stochastic approximation EM (SAEM) algorithm to PDEs has been described^34^. General PDE libraries discretize automatically. Of these, DifferentialEquations.jl with MethodOfLines.jl comes closest, with derivatives, GPU batches, dosing through callbacks and partial coupling to compartments. None combines, in one open tool, equation-level notation for continuous and categorical axes, compartments, dosing regimens and NONMEM-style data, derivatives with respect to doses, a conservation ledger and population estimation. TenQSP is meant to complement these tools.

### Limitations

Models are deterministic and densities continuous, so tails far below one cell persist unless an extinction threshold is declared, which in R5 decided whether the tumor relapsed. Grids are fixed products of one-dimensional axes (planar, cylindrical or spherical), so irregular geometries and adaptive refinement are outside the model class. TenQSP has no library of pre-built compartmental PK models. Closed-form models are written as formulas of time, as in NONMEM’s $PRED, and others as equations. TenQSP cannot import SBML or export to NONMEM, and it rejects NONMEM records it would interpret differently, such as steady-state doses and resets. Reverse-mode derivatives need large amounts of memory for long dosing courses on large grids. TenQSP-fit estimates by FOCE-I or Hamiltonian Monte Carlo but not yet by SAEM or importance sampling (both planned), and does not yet support inter-occasion variability or time-varying covariates.

### Outlook

A NONMEM export would let a model built in TenQSP be estimated with established tools, a stochastic extension would cover small populations, and a shared collection of verified structured models, starting with the 12 here, would let them be reused as compartmental models are. Diagnostics for estimating structured models with TenQSP-fit will be described separately.

## Supporting information

Model code

## Study Highlights

### What is the current knowledge on the topic?

Delays due to age or maturation are usually modeled with chains of transit compartments, which imply Erlang-distributed delay times. Established population-modeling software does not solve partial differential equations (PDEs) directly, so the modeler must discretize them, by hand or from templates.

### What question did this study address?

Whether structured-population PDE models can be written as equations and then dosed, verified, differentiated and fitted within a pharmacometric workflow.

### What does this study add to our knowledge?

TenQSP and TenQSP-fit are open-source tools that do this. TenQSP passed all 78 verification checks across 12 reference models. Transit chains are an exact special case, and the chain length changed an early viral growth rate by up to 1.39-fold, while fixed chains overestimated the total absorption delay by up to 39%.

### How might this change drug discovery, development, and/or therapeutics?

Modelers can represent age, maturation, resistance and spatial structure directly, see what their numerics assume, and estimate parameters with derivatives from the solver, instead of choosing a chain length for convenience.

## Acknowledgments

Use of artificial intelligence: TenQSP and TenQSP-fit were developed with Claude Code (Anthropic) as a coding assistant, to the author’s design, and were reviewed and tested by the author. Their correctness rests on the verification suite described here and on automated testing on Linux, macOS and Windows. Under the author’s direction, Claude Code ran the analyses, wrote the figure and table scripts, searched the literature, checked the references against PubMed and Crossref, and produced an initial draft of the text. The author revised the draft line by line with the assistance of Claude (Anthropic). The AI did not invent or alter data: every reported number is produced by a deposited script in the tenqsp-paper repository from simulated or public data. The author checked the reported numbers against those scripts and takes full responsibility for the content.

## Author Contributions

D.C. wrote the manuscript, designed the research, performed the research, analyzed the data, and contributed new analytical tools (TenQSP and tenqsp-fit).

## Data and Code Availability

TenQSP 0.9.1 (doi:10.5281/zenodo.24435734) and TenQSP-fit 0.3.0 (doi:10.5281/zenodo.24438775) are available from PyPI, GitHub and Zenodo. All scripts, model files and stored results are in the tenqsp-paper repository (doi:10.5281/zenodo.24547876), at version v1.0, the tagged version that produced this paper. The theophylline data are public (R `datasets::Theoph`); all other data are simulated by the scripts.

## Supplementary Information Titles

Supplementary Information: S1 notation and model class; S2 the transit-chain equivalence, schemes and positivity; S3 boundary conditions as face fluxes; S4 time integration, the Jacobian and derivatives; S5 verification (Table S2, 78 checks; Figure S1, the 12 reference models); S6 growth rates and thresholds; S7 estimation experiments (Table S1, agreement with NONMEM); S8 case-study models and the Lorz et al.^6^ reproduction; S9 performance (Table S3; Figure S4); S10 reproducibility, and Table S4 (Table 1 in detail, with its sources).

