## Supplementary information for "TenQSP: verified, differentiable, structured-population PDE models for pharmacometrics and quantitative systems pharmacology"

Dongwoo Chae

Contents: S1 notation reference and the model class; S2 discretization; S3 boundary conditions; S4 time integration, the Jacobian and derivatives; S5 verification (Table S2, Figure S1); S6 growth rates and thresholds; S7 estimation experiments (Table S1, Figures S2–S3); S8 case-study models; S9 performance (Table S3, Figure S4); S10 reproducibility, and Table 1 in detail (Table S4).

---

#### S1 Notation reference and the model class

##### The model class

A TenQSP model consists of **fields** and **compartments**. A field $u(t, a_1, …, a_d)$ is a density over one or more **axes**. An axis is continuous (an interval divided into cells, such as age, maturation, depth or a trait level) or categorical (a finite set of labels, such as organs, tissue spaces or phenotypes). A continuous axis is planar, cylindrical or spherical; in the latter two, cell volumes and face areas follow the geometry. A compartment is an ordinary state variable. Each field is stored as an array with one dimension per axis, so a field over organ × space is a 9 × 3 array and a field over depth × resistance a 40 × 100 array.

The equation of a field may contain, along a continuous axis, **transport** $-\partial(v\,u)/\partial a$, with a velocity that may depend on time, the axis and other states; **diffusion** $\partial(D\,\partial u/\partial a)/\partial a$; or both (a Fokker–Planck operator). It may also contain **losses** at a per-capita rate, **reactions** (any expression in the states, evaluated cell by cell) and, along a categorical axis, **transitions** between categories at the rates of a declared matrix. Each operator acts along one axis, so an operator on several axes is a Kronecker sum of one-dimensional operators; a joint transition over two categorical axes is declared explicitly.

A **boundary condition** is given at each end of a continuous axis that needs one: a flux (for example renewal, where new cells enter at age 0), outflow, a held value, or an exchange with a compartment. An end that is not mentioned is closed (no flux), except the end that the flow reaches along a one-way axis, which must be stated. **Integrals** of a field over one or more axes, and the value of a field at an end, may appear in any equation, so fields and compartments are coupled through them and through boundary fluxes. **Doses** act on compartments or on fields; repeated doses, infusions, lag times and bioavailability are supported. A model with no equations at all, whose outputs are formulas of time (NONMEM’s `$PRED`), is also a TenQSP model.

#### Notation and its Python equivalents

Models are written as plain text (`.tq` files; Figure 1A) or built with the Python interface; both give the same intermediate representation. One statement is written per line; a statement continues on the next line when that line is indented, starts with an operator, or follows an open bracket or a comma. `#` starts a comment, and the order of statements does not matter. The table below lists the constructs used in this paper. Every example was checked with TenQSP 0.9.1: written in the notation and with the Python calls, six small models (transit absorption, a sphere with diffusion and a held surface value, transport with dispersion, a two-organ model with transitions, fluxes and slices, an oral PK model with a lag and a bioavailability, and a formula model) gave identical solutions.

**Notation and Python interface** (`m = tq.Model("name")`).

| Construct | Notation | Python |
| --- | --- | --- |
| model name | `model transit` | `tq.Model("transit")` |
| continuous axis | `axis z in [0, 1] n=4 kind=one_way` | `z = m.axis("z", 0, 1, 4, kind="one_way")` |
| axis geometry | `axis r in [0, 1] n=40 geometry=spherical` | `m.axis("r", 0, 1, 40, geometry="spherical")` |
| categorical axis | `axis sub categorical [vascular, cellular]` | `m.axis("sub", labels=["vascular", "cellular"])` |
| parameters | `param MTT=2, ka=1.2` | `MTT, ka = m.params(MTT=2, ka=1.2)` |
| without a value (given when solving or fitting) | `param CLint` | `m.params("CLint")` |
| one value per category | `param Kp[organ] = {gut: 2, liver: 3}` | `m.param("Kp", {"gut": 2, "liver": 3}, over=organ)` |
| a table over two axes | `param V[organ, sub] = {gut: {vascular: 0.1, …}, …}` | `m.param("V", {…}, over=[organ, sub])` |
| field | `field u(z) units=mg` | `u = m.field("u", axes=[z], units="mg")` |
| field of concentrations (amount = value × weight) | `field C(organ, sub) weights=V` | `m.field("C", axes=[organ, sub], weights=V)` |
| compartment | `compartment Cart volume=V_art` (optional: an equation declares it) | `m.compartment("Cart", volume=V_art)` |
| named formula | `ktr = 4/MTT`; over axes, `V(organ, sub) = Vorg[organ]*frac[sub]` | `m.define("V", Vorg[organ]*frac[sub])` |
| integral or sum | `rho = int_x(n)`; `sum_organ(sum_sub(C))` (amounts, with weights) | `m.integral(n, over=x, name="rho")` |
| transport (conservation form) | `d_t(u) = -d_z(u/MTT)` | `m.advect(u, axis=z, velocity=1/MTT)` |
| transport scheme | `… using sharp` at the end of the equation | `scheme="sharp"` |

| | | |
|---|---|---|
| | (default `erlang`) | |
| diffusion | `d_t(s) = d_r(Ds*d_r(s)) + …` | `m.diffuse(s, axis=r, D=Ds)` |
| per-capita loss | `- kd*rho*n` (a factor times the field) | `m.hazard(n, kd*rho)` |
| any other term | `(1 - x)*s*n` (cell by cell) | `m.reaction(n, (1 - x)*s*n)` |
| compartment equation | `d_t(Ac) = ka*Aa - CL/V*Ac` | `m.ode(Ac, ka*Aa - CL/V*Ac)` |
| boundary: a flux | `at z=0: u/MTT - disp/MTT*d_z(u) = 0` (under the field’s equation; the left side is the flux the equation gives) | `m.at(u, z=0, flux=0)` |
| boundary: inflow | `at z=0: Transit/T_mat = ktr*Prol` | `m.at(Transit, z=0, flux=ktr*Prol)` |
| boundary: held value | `at r=1: s = s1` | `m.at(s, r=1, value=s1)` |
| boundary: outflow | `at z=1: outflow` | `m.at(u, z=1, outflow=True)` |
| a field at an end | `u(z=1)` | `u(z=1)` |
| transitions | `transitions X on sub: vascular -> cellular = PS, cellular -> vascular = PS/Kp[organ]` | `m.transitions("X", axis=sub, rates={"vascular->cellular": PS, …})` |
| transition term | `d_t(C) = trans_sub(X, C)` (cells switch; `trans_s(M, div)` for a fraction of a production) | `m.transition(C, axis=sub, matrix=X, of=C)` |
| equation on a slice | `d_t(C[organ=liver, sub=cellular]) = -CLint/Kp[organ]*C/V` | the same calls on `C.at(organ="liver", sub="cellular")` |
| flux between two places | `flux J: C[organ=liver, sub=vascular] -> Cb = Q*C`, then `-J/V` and `+J/2` in the two equations | `m.transfer(C.at(organ="liver", sub="vascular"), to=Cb, rate=Q)` |
| value at time 0 | `Prol(0) = circ0`; a density `n(0) = 0.1*exp(-(x - 0.5)^2/0.005)`; an amount and a shape `u(0) = 100*point(z, at=0.125)` | `m.init(Prol, circ0)`; `m.init(u, total=100, shape=tq.point(z, at=0.125))` |
| doses in the model | `dose depot at t=0, 12: 100`; `dose C[organ=gut, sub=vascular] at t=0 to 48 every 12: 100` | `m.dose(depot, times=[0, 12], amounts=100)` |
| doses given when solving | (not in the text) | `regimen=tq.bolus("Ac", 90, times=[0])`, `tq.infusion("Cven", rate=10, duration=1e4, start=0)` |
| lag time, bioavailability | `lag depot = tlag`; `bioavailability depot = F` | `m.lag(depot, tlag)`; `m.bioavailability(depot, F)` |
| output | `observable conc = Ac/V` | `m.observable("conc", Ac/V)` |
| a model given by formulas | no `d_t`; `observable conc = D*ka/(V*(ka - ke))*(exp(-ke*t) - exp(-ka*t))` | `m.observable("conc", "D*ka/(V*(ka - ke))*(exp(-ke*t) - exp(-ka*t))")` |
| another grid, the same file | (not in the text) | `tq.load("model.tq", cells={"z": 10})` |

**How an equation is read.** `d_t(F) = …` is split into its terms, and each is recognized: `-d_a(v*F)` is transport of F along a at velocity v (which may depend on states and change sign; upwinding is automatic), `d_a(D*d_a(F))` is diffusion, a term `-r*F` with r free of F is a loss with its own line in the conservation ledger, `trans_s(M, X)` is a transition, and anything else is a reaction evaluated cell by cell. Transport not in conservation form (`-v*d_a(I)`), diffusion with a minus sign, a boundary condition whose left side is not the flux of the equation above it, a nonlinear boundary condition, and an unstated end of a one-way axis are refused, each with the line number and what to write instead.

**Inspecting a model.** `m.to_latex()` prints the equations as read, with every transition written out category by category (Figure 1B). `m.explain()` states how each term is discretized (an `erlang` transport as the transit chain it is:

number of compartments, rate, mean transit time and CV), lists every boundary condition including the defaults, the starting values and what starts at 0, matches a term written in several equations and points out one missing from a place’s own equation, and lists every numerical safeguard (Figure 1C). `m.validate()` reports structural problems in plain language before anything is solved, and `m.diagnostics(sol)` checks a solution (negative values, populations lost below the absolute tolerance, segments retried with Radau, the ledger). Unknown options raise an error.

A small model using most of the constructs above (two organs, two spaces, transitions, a flux, slices and a repeated dose); it reads, validates and solves, with `CLint` given when solving:

```
model ex
axis organ categorical [gut, liver]
axis sub categorical [vascular, cellular]
param Vorg[organ] = {gut: 1.2, liver: 1.8}
param frac[sub] = {vascular: 0.1, cellular: 0.9}
param Kp[organ] = {gut: 2, liver: 3}
param PS=10, Q=20, CLint
V(organ, sub) = Vorg[organ]*frac[sub]
field C(organ, sub) weights=V
compartment Cb volume=2
transitions X on sub: vascular -> cellular = PS, cellular -> vascular = PS/Kp[organ]
transitions portal on organ: gut -> liver = Q
flux J: C[organ=liver, sub=vascular] -> Cb = Q*C
d_t(C) = trans_sub(X, C)
d_t(C[sub=vascular]) = trans_organ(portal, C)
d_t(C[organ=liver, sub=vascular]) = -J/V
d_t(C[organ=liver, sub=cellular]) = -CLint/Kp[organ]*C/V
d_t(Cb) = J/2
dose C[organ=gut, sub=vascular] at t=0 to 48 every 12: 100
observable amount = sum_organ(sum_sub(C))
```

---

---

### S2 Discretization: the transit-chain equivalence, the two transport schemes, positivity and geometry

#### Finite volumes

A continuous axis $[a_0, a_n]$ is cut into $n$ cells $[a_{i-1/2}, a_{i+1/2}]$ of width $\Delta a_i$; the cells may have unequal widths. The unknown in cell $i$ is the cell average $u_i(t) = \Delta a_i^{-1} \int u(t, a)\, da$ over the cell, so $u_i \Delta a_i$ is the amount in the cell.

Integrating the equation $\partial_t u = -\partial_a F + r$ over a cell, where $F$ is the flux along the axis (transport plus diffusion, positive toward larger $a$), gives

$$\frac{d u_i}{dt} = \frac{-F_{i+1/2} - F_{i-1/2}}{\Delta a_i} + r(u_i, \ldots).$$

Each face flux is computed once and used for the two cells that share the face, so the interior fluxes cancel in the sum over cells and

$$\frac{d}{dt} \sum_i u_i \Delta a_i = F_{1/2} - F_{n+1/2} + \sum_i r_i \Delta a_i.$$

The total changes only through the two end faces and the local terms, to rounding, for any grid and any velocity. This is the property the conservation ledger checks (S4).

Initial values are cell averages as well: a named shape (`point`, `normal`, `gamma`, `uniform`) gives each cell its exact share of the mass from differences of the distribution function, and any other formula of the coordinate is averaged over the cell by three-point Gauss–Legendre quadrature.

#### Transport: flux splitting by the sign of the velocity

At a face with velocity $v$ the transport flux takes the value from the side the flow comes from:

$$F_{i+1/2} = \max(v, 0) u^L_{i+1/2} + \min(v, 0) u^R_{i+1/2},$$

where $u^L$ and $u^R$ are the reconstructed values just left and right of the face. The velocity may change sign along the axis or over time without any branching in the code.

A velocity that depends on the coordinate is evaluated at the face; one that depends on cell values (a field, a total) is interpolated linearly between the two neighboring cell centers, weighted by distance so that nonuniform grids stay consistent.

The two schemes differ only in $u^L$ and $u^R$, and the user chooses one explicitly (`using erlang`, the default, or `using sharp`).

#### The `erlang` scheme and the transit-chain equivalence

With `erlang` the face values are the neighboring cell averages, $u^L_{i+1/2} = u_i$ and $u^R_{i+1/2} = u_{i+1}$ (first-order upwinding). Take a constant velocity $v > 0$ on $N$ equal cells of width $\Delta a = L/N$ and write the equation in amounts $A_i = u_i \Delta a$:

$$\frac{d A_i}{dt} = k A_{i-1} - k A_i, k = \frac{v}{\Delta a} = \frac{Nv}{L}.$$

This is, term for term, a chain of $N$ transit compartments with transfer rate constant $k$. A unit of material entering the first cell leaves the last after a sum of $N$ independent exponential times with rate $k$, that is, an Erlang (gamma) time with shape $N$, mean $N/k = L/v$ and coefficient of variation $1/\sqrt{N}$. The equivalence is exact rather than asymptotic; it holds for any $N$ and is checked to solver tolerance against hand-written chains (Table S2).

The same scheme read as a discretization of the transport equation explains what $N$ means. Expanding $u_{i-1}$ about $a_i$ in the semi-discrete equation $d\,u_i/dt = -v(u_i - u_{i-1})/\Delta a$ gives the modified equation

$$\partial_t u + v\,\partial_a u = \frac{v\,\Delta a}{2}\,\partial_a^2 u + O(\Delta a^2),$$

so first-order upwinding solves, to leading order, transport with a numerical diffusion $D_{\text{num}} = v\Delta a/2$. For transport with diffusion $D$ over a length $L$, the time to cross is inverse-Gaussian with mean $L/v$ and variance $2DL/v^3$, so its squared coefficient of variation is $2D/(vL)$. With $D = D_{\text{num}}$ this is $\Delta a/L = 1/N$, the Erlang value. The numerical diffusion of the scheme and the variability of the chain are therefore the same quantity: refining an `erlang` grid makes the delay sharper rather than converging to undispersed transport. The number of cells therefore sets how much the transit time varies, and explain() reports this for every `erlang` axis.

The same relation gives the transport-with-dispersion model of R2 its interpretation: with $v = 1/\text{MTT}$ and $D = \text{disp}/\text{MTT}$ on $z \in [0,1]$, the transit-time CV is approximately $\sqrt{2\,\text{disp}}$ for small disp, so a chain of $N$ compartments corresponds to $\text{disp} \approx 1/(2N)$.

#### The `sharp` scheme

`sharp` reconstructs a straight line in each cell and reads the face values from it (MUSCL): $u_{i+1/2}^{L} = u_i + s_i(a_{i+1/2} - a_i)$ and $u_{i-1/2}^{R} = u_i - s_i(a_i - a_{i-1/2})$, with $a_i$ the cell center. The slope $s_i$ comes from the gradients across the cell’s two faces, $g_{-¿=(u_i-u_{i-1})/(a_i-a_{i-1})¿}$ and $g_{+¿=(u_{i+1}-u_i)/(a_{i+1}-a_i)¿}$, through the van Leer limiter (van Leer 1974):

$$s_i = ¿$$

On a uniform grid the limited slope keeps every face value between the averages of the two cells that share the face, so the reconstruction creates no new extrema (on cells of unequal width this bound can fail; see Positivity). Where the solution is smooth and away from its peaks the scheme is second order (the limiter clips smooth extrema to first order), and refining the grid converges to transport without spread; at a peak or a trough the slope is zero and the scheme is locally first order. Observed orders in Table S2 are 2.6 on a smooth problem (hepatic availability) and lower where the exact solution has a kink.

At the ends, an end cell uses a limited slope when the value on its outer face is known: at an inflow without diffusion (the value is $J/v$ for an entering flux $J$) or at a held (Dirichlet) value. Where the end value is not known but material may enter (an inflow with diffusion, a Robin end), the end cell’s slope is limited from the two nearest interior gradients. Otherwise (zero flux, outflow) the end cell’s slope is zero and the scheme is first order there.

The drawback of `sharp` is that the solver must follow a front from cell to cell, which limits its steps and changes the Jacobian more often; on the models in the documentation’s performance page it costs about 3 to 11 times as much as `erlang`. The derivative of the limiter is also the slow path for gradients (Table S3).

#### Diffusion

Diffusion uses the two-point flux across each interior face,

$$F_{i+1/2} = -D_{i+1/2} \frac{u_{i+1} - u_i}{a_{i+1} - a_i},$$

with the face diffusivity the series (harmonic) combination of the two half-cells,

$$\frac{a_{i+1} - a_i}{D_{i+1/2}} = \frac{\Delta a_i / 2}{D_i} + \frac{\Delta a_{i+1} / 2}{D_{i+1}},$$

so that a cell with $D = 0$ blocks its faces. A diffusivity is never altered: a negative value is used as given and reported by the diagnostics as anti-diffusion. A transport and a diffusion term along the same axis add their face fluxes, which gives the Fokker–Planck operator.

#### Positivity

On uniform grids, and at ends without flow through a Robin condition, the semi-discrete equations preserve non-negativity for both schemes. With `erlang` and two-point diffusion with $D \geq 0$, the flux terms are linear in the cell values with non-negative off-diagonal coefficients (the Jacobian of the flux part is a Metzler matrix), so a cell at zero can only gain. With `sharp`, if $u_i = 0$ while its neighbors are non-negative, the cell is a local minimum, its limited slope is zero, its outgoing face value is zero and its incoming face value lies between non-negative averages; again $d u_i / dt \geq 0$. The ends behave the same way: an outflow carries the edge cell’s own value, and a held or exchanged value enters only through the upwind or half-cell fluxes of S3. Two configurations fall outside this argument in TenQSP 0.9.1 and can drive an empty cell negative: `sharp` on cells of unequal width, where the harmonic slope no longer bounds the face value, and a Robin end with flow, whose outflow carries the face value rather than the edge cell’s own value. Both are listed among the release’s known issues; none of the models in this paper uses either (all grids are uniform, and every end with flow is an inflow, outflow or held value).

Reactions are the user’s, and TenQSP does not impose positivity on them: a loss proportional to the state keeps a field non-negative, a constant loss does not.

The time integrator does not guarantee positivity. BDF of order above one is not positivity preserving for every step size, and an implicit solver controls the error only to its absolute and relative tolerances, so a quantity near zero can undershoot by about the absolute tolerance. Unless the user declares an extinction threshold, TenQSP does not clip, cap or floor any value to hide this: negative values are kept, reported by `diagnostics(sol)`, and an undershoot below $-10 \times$ atol raises a `NegativeValuesWarning` at the end of the run. In the tumor spheroid (R5), pure selection amplified the far tails of the resistance distribution, the default absolute tolerance did not control them, and the run went negative; the diagnostics showed it, and the paper’s runs use a much smaller absolute tolerance. (The functions that do clip, such as the distribution functions behind the `beta` and `uniform` starting shapes, act on coordinates, not on states.)

#### Geometry

A continuous axis may be planar (the default), cylindrical or spherical. In the latter two the axis is a radius, starting at zero or above, the field is a density per unit volume, and fluxes cross surfaces whose area grows with the radius. Face areas and cell volumes are

| Geometry | Face area at radius $r$ | Volume of cell $[r_0, r_1]$ |
| --- | --- | --- |
| planar | 1 | $r_1 - r_0$ |
| cylindrical (per unit length) | $2\pi r$ | $\pi (r_1^2 - r_0^2)$ |
| spherical | $4\pi r^2$ | $4/3\pi (r_1^3 - r_0^3)$ |

and the cell equation becomes $du_i/dt = -(A_{i+1/2} F_{i+1/2} - A_{i-1/2} F_{i-1/2})/V_i + r_i$. The volumes are exact, so sums of cell values times volumes are amounts and mass balance holds as in the planar case. At a center $r=0$ the face area is zero, so nothing crosses it whatever the condition there.

#### Several axes

A field over several axes is stored as an array with one dimension per axis, and every operator acts along one axis at a time, cell by cell over the others; transitions along a categorical axis act through a generator matrix whose columns sum to zero, applied move by move without forming the matrix. For constant coefficients the operator of a field $B(z,s)$ is therefore the Kronecker sum $A_z \otimes I_s + I_z \otimes M_s$, and the number of nonzero couplings per cell does not depend on the grid.

### S3 Boundary conditions as face fluxes

Every boundary condition enters in one place: the flux through the end face of the axis. No ghost cells are added. Fluxes follow one sign convention, that of the equations: positive toward larger coordinates, so a positive flux enters the field at the lower end and leaves it at the upper end. Below, $u_e$ is the edge cell’s average, $\Delta a_e$ its width, $D_e$ its diffusivity, $g = D_e/(\Delta a_e/2)$ the conductance of the half-cell between the edge cell’s center and the end, and $v_{\text{in}} \geq 0$ and $v_{\text{out}} \leq 0$ the parts of the end-face velocity pointing into and out of the domain. Each condition also defines the field’s **value at the end**, $c_f$, which other equations may read (`I(a=upper)`, `C(z=1)`).

**Zero flux.** An end that is not mentioned is sealed: the flux is zero and $c_f = u_e$. The exception is the end that a flow along a `one_way` axis reaches: a model that does not say what happens there is refused, so that no material leaves the field unaccounted for.

**Outflow.** What the flow carries to the end leaves the field, by the upwind flux of the edge cell: $\max(v,0)u_e$ at the upper end, $\min(v,0)u_e$ at the lower end. Flow pointing into the domain contributes nothing (material that should enter is an inflow). The value at the end is $u_e$, so a compartment that receives the outflow adds $v\,I(a=\text{upper})$ to its own equation; in the Python interface `m.outflow(..., to=L)` routes it directly. Either way the ledger records the outflow, as absorbed or as routed.

**Inflow and renewal.** A flux written by the model enters as written, for example the newly infected cells entering infection age zero, `at a=0: v*I = k*B*P`, or births entering age zero as an integral of the field (renewal). Anything the flow carries outward through the same end leaves by the upwind flux. The value at the end follows from the half-cell balance below; for transport alone it is $J/v$, which `sharp` uses for the end cell’s slope.

**A flux condition that depends on the value at the end.** A general condition prescribes the flux along the axis as a formula that is linear in the field’s value at the end, for example a wake-up flux $\alpha B - \beta D$ at the shallow end of a dormancy depth, or an exchange $h(C - C_{\text{out}})$. Writing the flux into the domain as $a_{\text{in}} - h c_f$, and the transport side of the end as $v_{\text{in}} c_f + v_{\text{out}} u_e + g(c_f - u_e)$, the two must match, which gives the value at the end in closed form,

$$c_f = \frac{a_{\text{in}} + (g - v_{\text{out}}) u_e}{v_{\text{in}} + g + h},$$

and the flux $a_{\text{in}} - h c_f$. Where nothing sets the value (no inward flow, no diffusion and $h \le 0$), $c_f = u_e$ and the flow carries out what reaches the end; `explain()` lists that case. Formulas that are not linear in the end value (such as $k\,D^2$) are refused with a message.

**A held value (Dirichlet).** With the field held at $c$ on the end face, flow entering carries $c$ and flow leaving carries $u_e$ (upwind), and diffusion uses the gradient over the half-cell, $-D_e (u_e - c)/(\Delta a_e/2)$ at the lower end. The value at the end is $c$.

**Exchange with an outside level (Robin).** An end that exchanges with an outside level $c$ (a bulk liquid, plasma) at coefficient $h$, with diffusion inside, has two resistances in series, the exchange $1/h$ and the half-cell $1/g$. The flux into the domain is

$$\frac{c - u_e}{1/h + 1/g} = \frac{h\,g}{h + g}(c - u_e).$$

Using $h(c - u_e)$ alone, with the edge cell’s value in place of the value on the face, would be first-order accurate at the end; the series form is second order. It is written as $h\,g/(h + g)$ rather than with $1/h$, so $h$ may fall to zero, for example a coefficient proportional to a state, with a finite derivative. With flow across the same end as well, the inflow carries $c$, the outflow carries the face value $c_f$, and the exchange acts on $c_f$; the half-cell balance gives

$$c_f = \frac{(v_{\text{in}} + h)c + g\,u_e}{v_{\text{in}} + h + g}, \text{flux into the domain} = v_{\text{in}} c + v_{\text{out}} c_f + h(c - c_f),$$

which reduces to the series form when $v = 0$. Without diffusion the exchange is $h(c - u_e)$ plus the upwind flux of the flow.

**Harmonic averaging and boundaries together.** The same series argument gives the interior face diffusivity (S2): two half-cells with diffusivities $D_i$ and $D_{i+1}$ conduct like resistances $(\Delta a_i/2)/D_i$ and $(\Delta a_{i+1}/2)/D_{i+1}$ in series. A layered medium, such as a biofilm on an impermeable base, is therefore represented without special treatment of the interface, and a cell with $D = 0$ seals its faces.

**Exchange with a compartment.** When the outside level is a compartment (drug in the liquid around a biofilm), the model writes the exchange in both places, as the condition at the surface and as a term in the compartment’s equation reading the field at the surface (`h*(C(z=1) - M/V)`), as it would be written in a publication. In the Python interface `m.boundary(..., to=M)` takes what crosses from the compartment itself, so the two exchange mass exactly.

**Boundary fluxes in the ledger.** Every end of every field is a ledger channel of kind `boundary`, integrated alongside the states (S4), and a routed outflow or an exchange with a compartment appears on both sides. Because the interior fluxes cancel exactly, the change in a field’s amount is its starting amount plus its boundary channels plus its local terms; any difference is reported as the ledger’s mass-balance error, which was at round-off level for every reference model (Table S2). In the biofilm reference model, for example, the amount that entered the biofilm through its surface equals the amount the liquid lost.

### S4 Time integration, the Jacobian and derivatives

#### Stiff integration

The semi-discrete system is stiff: small cells crossed quickly, adsorption at high titers and fast exchanges coexist with slow growth and elimination. TenQSP integrates it with backward differentiation formulas (BDF) in the variable-order, quasi-constant-step form of scipy (the numerical differentiation formulas of MATLAB’s `ode15s`; Shampine & Reichelt 1997): orders 1 to 5, chosen as the run goes, with error control on every step. Each step solves its nonlinear system by a simplified Newton iteration with the matrix $I - cJ$, factorized once and reused over many steps; the Jacobian is recomputed only when Newton fails to converge. LSODA is not offered.

TenQSP has two implementations. The **scipy backend** (the default) uses scipy’s BDF integrator (Virtanen et al. 2020) with TenQSP’s sparse Jacobian and a sparse LU decomposition (SuperLU). If BDF fails on a segment, that segment is retried once with Radau IIA, and the retry is reported in the solution’s messages. The **JAX backend** is a port of scipy’s BDF to JAX: the same formulas, constants, and step-size and order rules, written as one compiled loop. This has been tested: on the same problem with the same first step, the port accepts the same sequence of steps as scipy’s own BDF, driven step by step, and gives the same answers to round-off; on the documentation’s benchmark models the two backends agree to $10^{-13}$ or better when both take the same steps. With their own step sequences, which diverge once the linear algebra differs (a dense LU inside JAX against SuperLU), they agree to the solver’s tolerance: within $5 \times 10^{-7}$ for every model of Table S3, and $2 \times 10^{-12}$ on the largest spheroid grid (16,242 states). Each order from 1 to 5 is also checked to converge at its order. The JAX backend has no Radau fallback; it provides what scipy cannot: derivatives and batches of parameter sets (`jax.vmap`).

It solves its linear systems in one of two tiers chosen by model size: a dense LU inside JAX up to 250 states (500 on a GPU), and above that SuperLU on the host, factorizing the same sparse matrix as scipy.

#### Segments, doses and events

A bolus is a jump in the state, which no ODE solver should step across. Doses therefore split a run into segments, and each segment starts afresh from the state just after the dose, at order 1. The first step is chosen by the usual starting rule (Hairer et al. 1993, §II.4) but never below $10^{-8}$ of the segment’s length, because a step near $10^{-12}$ h after a very large bolus leaves Newton’s corrections at the level of rounding. The starts and stops of infusions, and the switch times of conditions on time, are segment boundaries too; a condition on the state is an event, located on the step’s interpolant, where the run stops and restarts.

#### The Jacobian: pattern from structure, coloring and lifted integrals

Above 250 states (500 on a GPU), the Jacobian $J = \partial f / \partial y$ is never formed densely. Its sparsity pattern is read from the model’s equations, not found by probing the function: a cell couples to itself, to its neighbors along each axis (one on each side for `erlang` and diffusion, two for `sharp`), to the other categories of its own cell, and to the compartments and totals it reads. A pattern only has to contain every nonzero; the tests check it against a dense forward-mode Jacobian.

Columns that never share a row are given the same color by a greedy coloring (columns with the most entries first, each taking the smallest color not used by a column it shares a row with), and one forward-mode Jacobian–vector product per color recovers every entry of those columns (Curtis et al. 1974). The number of products depends on how many neighbors a cell has, not on how many cells there are: the documentation’s benchmark phage model needs 10 at 1,261 states and 10 at 100,489.

Totals over an axis (logistic crowding on the whole population, the total burst rate) couple every cell to every other and would make rows dense and the number of colors grow with the grid. TenQSP writes the right-hand side as $f(y) = g(y, q)$, with $q$ the totals the model declares and any value of a field read at an end, so that

$$J = \frac{\partial g}{\partial y} + \frac{\partial g}{\partial q} \frac{\partial q}{\partial y}.$$

$\partial g / \partial y$ is local and colored as above; $\partial q / \partial y$ has one row per total, computed in reverse mode, with totals over disjoint cells sharing a pass. The totals are intermediate quantities of the right-hand side, not extra states. Compartment equations, which may read whole fields, are rows computed the same way, one reverse pass each. Every entry is computed exactly by automatic differentiation rather than by finite differences.

#### The conservation ledger

Each ledger channel (a reaction or hazard term, a transition, a boundary end, a compartment rate term, a routed outflow, a dose, an infusion, the part of a dose not absorbed, an extinction) is integrated as an extra entry of the state vector whose rate is that channel’s rate. Because the interior fluxes cancel exactly, each field’s amount equals its starting amount plus the sum of its channels; a linear multistep method with an exact Jacobian keeps this linear relation to the accuracy of its Newton iterations, so the ledger balances to rounding error. The ledger entries do not steer the step sizes, and the tolerances are rescaled so that a run with the ledger is as accurate as one without.

#### Derivatives

TenQSP differentiates its discretized equations. Forward sensitivities are integrated with the states under the same error control, so they are derivatives of the discretized model’s solution to the solver’s tolerance; the replay of a recorded run (reverse mode) differentiates the computed solution itself, step for step, to round-off. The step sizes and orders are not differentiated. Derivatives come in one of two ways.

**Forward.** The run carries the derivative of every state with respect to each requested input alongside the solution (forward sensitivities, as in CVODES, Stan or nlmixr2). The cost grows with the number of inputs and nothing is stored beyond the run, so memory stays small. This gives the whole table of derivatives, every output time by every input, which Gauss–Newton and FOCE-type fits use.

**Reverse (record and replay).** The JAX BDF decides its steps inside a loop that reverse-mode differentiation cannot pass through, so a run with reverse derivatives is performed in two passes. The run is first solved as usual while every accepted step is recorded: its time, its order, the step-size changes, the Newton correction, the segment starts, the doses and extinctions. The same steps are then replayed as a fixed sequence, with no error control, rejection or Newton iteration. Each replayed step takes its value from the record, so the replay’s outputs equal the run’s to round-off, and its derivative is that of the step’s implicit equation by the implicit function theorem, solved with the step’s own factorization. Reverse-mode and forward-mode derivatives of the replay are then derivatives of the computed solution, and they agree with the forward sensitivities to the solver’s tolerance. A gradient of one objective costs the same whatever the number of inputs; for the spheroid of R5 (4,122 states, 96 inputs, four objectives) it was one recorded run and four backward passes.

**Step-size control for the derivatives.** In both modes the derivative enters the error test, so a solution that sits still while its derivative does not (a response at baseline while its production rate is estimated) cannot take steps too coarse for the derivative. In forward mode every derivative is tested; in reverse mode the run carries one directional derivative that mixes all inputs, each moved in proportion to its value with fixed random signs and weights so that none cancels another. Dose amounts and times, lag times and the switch times of conditions on time move with the parameters, so their derivatives are exact as well.

**The automatic choice.** By default (`derivatives="auto"`) TenQSP uses forward derivatives for up to 40 inputs and reverse above; the rule depends only on the number of inputs. It comes from measurements on the CPU: forward was faster for every full table of derivatives up to 100 inputs, and for a gradient up to about 40–50 inputs. The user can override it, for example `"forward"` for a least-squares fit with many parameters, or `"reverse"` for a gradient-based sampler.

**Failure.** A run that fails returns NaN outputs and NaN derivatives instead of raising an error, so an optimizer can step back, and `f.status(x)` says why (for example, “too many steps” when the step limit, 100,000 between two events by default, is reached).

**Memory.** Forward derivatives keep no record, so their memory is small: below 1 GB up to 4,122 states in Table S3. Reverse derivatives store the run. Because JAX compiles the function with arrays of fixed size, the record’s room is fixed when the function is built: by default twice the steps of the run at the starting values, rounded up by at most a quarter. A run that needs more returns NaN with a status that names the room to ask for. Memory grows with the record’s length, the number of states and, in a batch, the number of members. For the 48-dose course of the tumor spheroid (4,122 states), the derivatives of four objectives with respect to all 96 dose amounts and times took 26 minutes and a peak of 77 GB.

---

### S5 Verification: the 12 reference models

#### Design

Each of TenQSP’s 12 reference models is one of its tutorials, and each tutorial checks itself against an answer that does not come from TenQSP: a closed-form solution, a published ODE model written out by hand, a limiting case, the root of a characteristic or renewal equation, or a conservation law. Every check has a bound, written in the tutorial as an assertion, so a run that misses it stops with an error; the bounds are those of the cited release and were not adjusted for this paper. Where the reference answer is approached as the grid is refined, the check is a convergence study on three or more grids, and the observed order of convergence is the slope of log(error) against log(number of cells), over all grids and for each doubling.

Every run keeps a conservation ledger (Methods), and the largest mass-balance error of each ledger is reported as a check of its own.

The tutorials are taken from the source distribution of the TenQSP release on PyPI and run unchanged, one process each, by `tables/tableS2_runs.py`, which stores the quantity each check measures; `tables/tableS2_verification.py` writes Table S2 from the stored values, and `figures/fig4_verification.py` draws Figure 4 from the same values.

#### The models

**01 Transit compartments** (Savic et al. 2007). Drug in transit as a density over a transit axis z on 4 `erlang` cells, emptying into an absorption compartment. Checked against the chain of four transit compartments written as ODEs, against the Erlang(N) delay for N = 1 to 64, and against Savic’s closed-form input.

**02 Gut absorption** (Willmann et al. 2003, 2004; Yu & Amidon 1999). Two fields: the stomach, over the time since the dose was swallowed (160 cells), so that gastric emptying can follow a Weibull time course, and the small intestine, over position along it (50 cells), with the colon and the body as compartments. Checked against the Weibull survival function, the closed-form fraction absorbed under plug flow, the compartmental absorption and transit (CAT) model with 7 compartments, and a 14-dose regimen against the sum of shifted single doses; the same model written in the notation and with the Python interface must agree.

**03 Myelosuppression** (Friberg et al. 2002). The maturation chain as an axis of 3 `erlang` cells between proliferating and circulating cells (Figure 1). Checked against the published equations, the steady state without drug, the mean maturation time, and the convergence of the `sharp` scheme to the mean transit time.

**04 Lifespan indirect response** (Krzyzanski et al. 1999). Cells as a density over age a (400 cells), produced at age zero and removed at the end of a fixed or distributed lifespan. Checked against the closed-form step response (with its kink at $t = T_R$), gamma-distributed lifespans, and drug-stimulated production.

**05 Hepatic dispersion** (Roberts & Rowland 1986). Drug in the liver as a density along the sinusoid with axial dispersion (100 cells). Checked against the closed-form availability F of the dispersion model, its limits (parallel tube, well stirred), tanks in series, and the mean and variance of the transit time after a bolus.

**06 Whole-body PBPK** (Jones & Rowland-Yeo 2013). One field over 9 organs × 3 spaces with arterial and venous blood as compartments (Figure 5). Checked against 29 hand-written ODEs, $AUC = Dose/CL_H$, the steady state under infusion, tissue-to-plasma ratios and the series-resistance formula for hepatic clearance.

**07 HIV infection age** (Nelson et al. 2004; Rong et al. 2007). Infected cells as a density over infection age (120 cells) with uninfected cells and virus as compartments. Checked against the standard three-ODE model, $R_0$ and the set point from quadrature, the set-point age profile, the early growth rate as the root of the renewal equation, and the responses to perfect protease and reverse-transcriptase inhibitors.

**08 Age-structured population** (McKendrick 1926). A density over age (240 cells) with births at age zero as an integral of the field. Checked against exponential decay without births, the solution along characteristics, the Euler–Lotka growth rate, the stable age distribution and a fixed lifespan.

**09 Persisters and dormancy** (Balaban et al. 2004; Nielsen et al. 2007). A two-state switch, a model in which switching depends on the total, and a Fokker–Planck operator over a dormancy coordinate (200 cells). Checked against the matrix exponential, the slow eigenvalue, the hand-written Nielsen equations, conservation, the closed-form steady state and a two-state model with rates derived from the landscape.

**10 Biofilm penetration** (Stewart 1996). Drug diffusing into a biofilm of 40 cells with reaction, coupled to a well-mixed liquid. Checked against the cosh profile, the effectiveness factor $\tanh(\varphi)/\varphi$, Crank’s series without reaction (Crank 1975), and the liquid concentration with the biofilm as a sink.

**11 Phage plaque fronts** (Yin & McCaskill 1992; Fort & Méndez 2002). Bacteria and free phage over space (240 cells) and infected cells over space × infection age (240 × 40), 10,080 states. Checked against the root of the characteristic equation for phage growth, the Fisher–KPP front speed without a latent period, and front speeds from the linear theory.

**12 Drug-tolerance continuum** (Lorenzi et al. 2016; Chisholm et al. 2015). Tumor cells as a density over a tolerance level (160 cells) with drug-induced drift. Checked against the balances of the source paper’s Theorems 1 and 2, the moments of the phenotype distribution, and a reduction to three ODEs, including a course of doses and a drug holiday.

#### Results

All 78 checks met their bounds (Table S2). Exact equivalences held to the solver tolerance: the `erlang` axis against the published chain (transit absorption $1.9 \times 10^{-11}$ mg/L; Friberg $4.3 \times 10^{-10} \times 10^9$ cells/L), the PBPK field against 29 hand-written ODEs ($1.3 \times 10^{-9}$, relative), the gut model against the CAT model ($3.0 \times 10^{-8}$ of the dose), and tanks in series against the dispersion model without dispersion ($1.2 \times 10^{-15}$). Closed forms were matched, including the hepatic availability $F$ ($5.3 \times 10^{-7}$ on 160 cells), growth rates as roots of Euler–Lotka and renewal equations ($5.3 \times 10^{-6}$ to $1.7 \times 10^{-3}$, relative), biofilm steady profiles ($2.4 \times 10^{-3}$ of the bulk concentration) and front speeds of Fisher–KPP type ($3.6 \times 10^{-3}$). Every conservation ledger balanced to round-off (largest mass-balance error $3.3 \times 10^{-15}$, relative). Observed orders of convergence were 1.01 for `erlang` (first order by design) and, for `sharp` (second order where the solution is smooth), 2.59 for the hepatic availability, 1.75 for the McKendrick density, 1.72 for the tumor size under doses and a holiday and 1.33 for the mean maturation time, problems whose solutions are less smooth; and 0.74 at the corner of the lifespan step response, where the exact solution has a kink. The 12 tutorials ran in 631 s in all, one process each; tutorial 02 took 258 s and tutorial 11 123 s.

**Curved geometry** (`checks/geometry_effectiveness.py`; not one of the 78 checks). None of the tutorials uses a curved radius, which the spheroid of R5 does. Steady diffusion with first-order uptake in a sphere and in an infinite cylinder of radius 1, with the concentration held at 1 on the surface, has a closed-form mean over the volume (the effectiveness factor: $3(\varphi \coth \varphi - 1)/\varphi^2$ and $2I_1(\varphi)/(\varphi I_0(\varphi))$). For $\varphi = 1$, 3 and 10 on 10 to 80 cells, the error fell at second order in both geometries (observed orders 1.98–2.00 for $\varphi = 1$ and 3, approaching 1.99 from 1.83 for $\varphi = 10$) and was $6.0 \times 10^{-4}$ (sphere) and $6.4 \times 10^{-4}$ (cylinder) at 40 cells for $\varphi = 3$, the resolution of the spheroid’s depth axis.

**Fronts from a steep start.** Two checks of tutorial 11 measure a difference from theory rather than an error. From a steep initial edge, the linear theory predicts that a plaque front moves at the minimal speed $c*$ of the linear spreading problem. The fronts ran 14.2% (phage decay rate $\delta = 0.05$ $h^{-1}$) and 7.3% ($\delta = 3$ $h^{-1}$) faster than c*, inside the tutorial’s stated range (−3% to +20%). The excess is not a transient or a grid effect: a front set only by its leading edge (a pulled front) approaches its speed slowly from below (Bramson 1983), not from above, and the same grid reproduced the shallow-start speed to 0.4%. It arises from an effect that the linear theory omits. It assumes an intact lawn wherever there are phage; behind the front the lawn is gone, phage released there are no longer adsorbed, live for $1/\delta$ and diffuse forward into the leading edge, so the front is partly pushed from behind. The faster the phage decay, the smaller this reservoir and the closer the speed to c*, as the two runs show. TenQSP thus reproduces the theory within its range of validity, and the check identifies where that range ends.

**Table S2. Verification across the 12 reference models.** Each row is one check a tutorial makes against a known result. “Measured” is the number the check measures, in the measure stated (absolute or relative); “Bound” is the tolerance the tutorial asserts. For a grid-convergence study the error is on the finest grid, and the observed order is the slope of log(error) against log(cells) over all grids, with the slope for each doubling in brackets. TenQSP 0.9.1; 631 s of run time in all.

| Model (reference) | What is checked | Measured | Measure | Observed order | Bound |
|---|---|---|---|---|---|
| **01** Transit compartments (Savic et al. 2007) | chain of 4 compartments (ODEs) = erlang axis on 4 cells | 1.9e-11 | abs., mg/L | | 1e-9 |
| | N erlang cells = Erlang(N) delay: arrival vs gamma CDF (N = 1, 4, 16, 64) | 5.2e-05 | abs., mg of 100 mg | | 1e-4 |
| | arrival rate vs Savic’s closed-form input | 4.9e-03 | rel. to peak rate (numerical derivative) | | 0.01 |
| **02** Gut absorption (Willmann et al. 2003, 2004; CAT model, Yu & Amidon 1999) | notation = Python API, same model | 1.8e-10 | abs., mg/L | | 1e-7 |
| | drug in stomach = Weibull survival function (2 cases) | 5.2e-01 | abs., mg of 100 mg | | 1 |
| | fraction absorbed in small intestine = closed form (log-linear ka, plug flow; 2 drugs) | 1.1e-03 | abs., fraction of dose | | 3e-3 |
| | 7 erlang cells = CAT model, F = 1 − (1 + ka T/7)^−7 | 3.0e-08 | abs., fraction of dose | | 1e-6 |
| | 14-dose regimen = sum of shifted single doses | 8.2e-10 | abs., mg/L | | 1e-6 |
| **03** Myelosuppression (Friberg et al. 2002) | 3 erlang cells = published model (ODEs, scipy) | 4.3e-10 | abs., $10^9$ cells/L | | 5e-9 |
| | no drug: right-hand side at baseline = 0 | 5.2e-18 | abs. | | 1e-12 |
| | no drug: Circ stays at Circ0 for 2000 h | 0 | abs., $10^9$ cells/L | | 1e-9 |
| | mean maturation time = MTT (3 and 30 erlang cells) | 1.8e-13 | abs., h | | 1e-6 |
| | sharp scheme: mean maturation time → MTT (100–400 cells) | 1.2e-04 | rel. to MTT | 1.33 (1.31, 1.34) | 1e-3 on 100 cells |
| **04** Lifespan indirect response (Krzyzanski et al. 1999) | sharp: step response vs closed form, largest error (at the corner t = T_R; 40–160 cells) | 8.1e-03 | rel. to the rise | 0.74 (0.74, 0.73) | 0.01 on 160 cells |
| | sharp, 160 cells: step response away from the corner | 3.3e-05 | abs., cells | | 1e-4 |
| | sharp, 160 cells: plateau = kin1 T_R | 1.4e-06 | abs., cells | | 1e-3 |
| | N erlang cells = gamma lifespans: closed-form step response (N = 4, 16, 160) | 7.0e-09 | abs., cells | | 1e-6 |
| | drug-stimulated production: R = integral of k_in over the last T_R (400 cells) | 6.4e-03 | rel. to the peak rise | | 0.01 |
| **05** Hepatic dispersion (Roberts & Rowland 1986) | availability F vs closed form (Roberts–Rowland), sharp, 20–160 cells | 5.3e-07 | abs., F | 2.59 (2.64, 2.59, 2.53) | 1e-6 on 160 cells |
| | availability F vs closed form, erlang, 20–160 cells | 7.8e-04 | abs., F | 1.01 (1.02, 1.01, 1.00) | first order |

| | | | | | |
|---|---|---|---|---|---|
| | D_N = 0.001: F = exp(−R_N) (parallel tube) | 4.0e-03 | rel. | | 0.01 |
| | D_N = 1000: F = 1/(1 + R_N) (well stirred) | 2.2e-04 | rel. | | 0.01 |
| | N erlang cells, no dispersion = tanks in series (N = 1, 3, 10) | 1.2e-15 | abs., F | | 1e-8 |
| | F at 5 values of D_N vs closed form | 5.3e-06 | abs., F | | 1e-4 |
| | bolus: mean transit time = 1 (D_N = 0.05, 0.17, 0.5) | 2.8e-05 | abs., V/Q | | 1e-4 |
| | bolus: variance = $2 D\_N − 2 D\_N^2 (1 − \exp(−1/D\_N))$ | 2.6e-04 | rel. | | 1e-3 |
| | bolus with elimination: amount out = F × dose | 3.6e-06 | abs., fraction of dose | | 1e-4 |
| | ledger: out + eliminated = dose | 6.7e-16 | abs., fraction of dose | | 1e-9 |
| **06** Whole-body PBPK (Jones & Rowland-Yeo 2013) | field over 9 organs × 3 spaces = 29 hand-written ODEs | 1.3e-09 | rel. | | 1e-6 |
| | tissues + blood + eliminated (ledger) = dose | 2.6e-13 | abs., mg of 100 mg | | 1e-6 |
| | ledger: largest mass-balance error | 2.0e-15 | rel. | | 1e-10 |
| | AUC = Dose/CL_H (membranes in series) | 2.9e-09 | rel. | | 1e-8 |
| | infusion: Css = R/CL_H | 8.8e-12 | rel. | | 1e-8 |
| | tissue:plasma = Kp_tissue (8 non-eliminating organs) | 5.0e-12 | rel. | | 1e-7 |
| | CL_H at PS = 10, 100, 1000 L/h = series formula | 9.5e-09 | rel. | | 1e-7 |
| **07** HIV infection age (Nelson et al. 2004; Rong et al. 2007) | constant rates = standard 3-ODE model (T, I, V) | 4.7e-08 | rel. | | 1e-6 |
| | $R_0$ on the grid vs quadrature (2 drug settings) | 9.9e-04 | rel. | | 2e-3 |
| | set point $T^* = T_0/R_0$ | 9.9e-04 | rel. | | 2e-3 |
| | set-point age profile = $b^* S(a)$ | 1.5e-04 | rel. to $b^*$ | | 1e-3 |
| | early growth rate = root of the renewal equation | 1.7e-03 | rel. | | 3e-3 |
| | perfect PI: $V = V^* \exp(−c t)$ | 1.4e-09 | rel. to $V^*$ | | 1e-6 |
| | perfect RTI: V from the characteristics | 9.5e-03 | rel. to $V^*$ | | 1.5e-2 |
| **08** Age-structured population (McKendrick 1926) | no births: $N = N_0 \exp(−\mu t)$ | 2.9e-13 | rel. | | 1e-9 |
| | age-dependent death: density vs characteristics (120–480 cells) | 9.2e-03 | L1, rel. | 1.75 (1.70, 1.81) | 1e-2, ratios > 3 |
| | growth rate = Euler–Lotka root | 5.3e-06 | rel. | | 1e-5 |
| | age profile = stable age distribution | 1.8e-05 | L1 | | 1e-4 |
| | fixed lifespan: total = kin min(t, T_R) | 4.3e-14 | rel. | | 1e-8 |
| **09** Persisters and dormancy, Fokker–Planck (Balaban et al. 2004; Nielsen et al. 2007) | two-state switch (Balaban) = matrix exponential | 1.7e-08 | rel. | | 1e-7 |

| | | | | | |
|---|---|---|---|---|---|
| | late slope of log(total) = slow eigenvalue | 1.1e-09 | rel. | | 1e-6 |
| | Nielsen model (switching depends on the total) = hand-written ODEs (5 concentrations) | 1.1e-07 | rel. | | 1e-6 |
| | Fokker–Planck, no growth or death: total conserved | 2.2e-16 | rel. | | 1e-12 |
| | steady state = closed form (80 cells) | 1.9e-03 | rel. to peak | | 5e-3 |
| | two wells: awake fraction = two-state model with rates from the landscape | 5.7e-04 | abs., fraction | | 1e-3 |
| | growth and kill: late slope = leading eigenvalue (finite differences, 1000 cells) | 2.9e-03 | rel. | | 0.01 |
| | ledger, growth and kill: largest mass-balance error | 3.2e-15 | rel. | | 1e-10 |
| **10** Biofilm penetration (Stewart 1996) | steady profile = cosh closed form ($\varphi = 0.5, 2, 5$) | 2.4e-03 | abs., fraction of Cb | | 3e-3 |
| | effectiveness factor = $\tanh(\varphi)/\varphi$ | 1.9e-03 | rel. | | 3e-3 |
| | no reaction: mean concentration = Crank’s series | 1.0e-03 | abs., fraction of Cb | | 2e-3 |
| | biofilm as a sink: liquid = Cin CL/(CL + G) | 1.6e-04 | rel. | | 1e-3 |
| | ledger: entered biofilm = left liquid | 5.4e-16 | rel. | | 1e-12 |
| | ledger: inflow = liquid + biofilm + destroyed + washed out | 4.2e-16 | rel. | | 1e-9 |
| **11** Phage plaque fronts (Yin & McCaskill 1992; Fort & Méndez 2002) | phage growth rate = root of the characteristic equation | 9.7e-04 | rel. | | 3e-3 |
| | no latent period: front speed = $2 \sqrt{(D r)}$ (Fisher–KPP) | 3.6e-03 | rel. | | 0.03 |
| | shallow start: front speed = $c(\lambda)$, linear theory | 3.6e-03 | rel. | | 0.01 |
| | steep start, $\delta$ = 0.05/h: front speed vs minimal speed c* | +14.2% | (c − c*)/c* | | −3% to +20% |
| | steep start, $\delta$ = 3/h: front speed vs c* | +7.3% | (c − c*)/c* | | −3% to +20% |
| | ledger (4 runs): largest mass-balance error | 3.3e-15 | rel. | | 1e-9 |
| **12** Tumor drug-tolerance continuum (Lorenzi et al. 2016; Chisholm et al. 2015) | notation = Python API, same model | identical | model descriptions compared | | identical |
| | no drug: size = Theorem 1 balance | 3.3e-05 | rel. | | 2e-4 |
| | no drug: mean level = 0 | 2.2e-10 | abs. | | 1e-4 |
| | no drug: variance = $\sqrt{(\beta/\eta)}$ | 5.7e-04 | rel. | | 2e-3 |
| | constant drug: size = Theorem 2 balance (with and without drift) | 9.0e-04 | rel. | | 1e-3 |
| | constant drug: mean level = balance | 5.4e-04 | abs. | | 1e-3 |
| | constant drug: PDE = | 9.0e-04 | rel. | | 2e-3 |

| | | | | | |
|---|---|---|---|---|---|
| | three ODEs, size (160 cells) | | | | |
| | constant drug: PDE = three ODEs, mean level (160 cells) | 5.4e-04 | abs. | | 1e-3 |
| | doses and holiday: PDE vs three ODEs, size (160, 320 cells) | 1.3e-03 | rel. | 1.72 | 1.5e-3 on 320 cells |
| | ledger (2 runs): largest mass-balance error | 1.7e-15 | rel. | | 1e-10 |
| | bounded level: size on 100 vs 200 cells | 7.5e-04 | rel. | | 1e-3 |

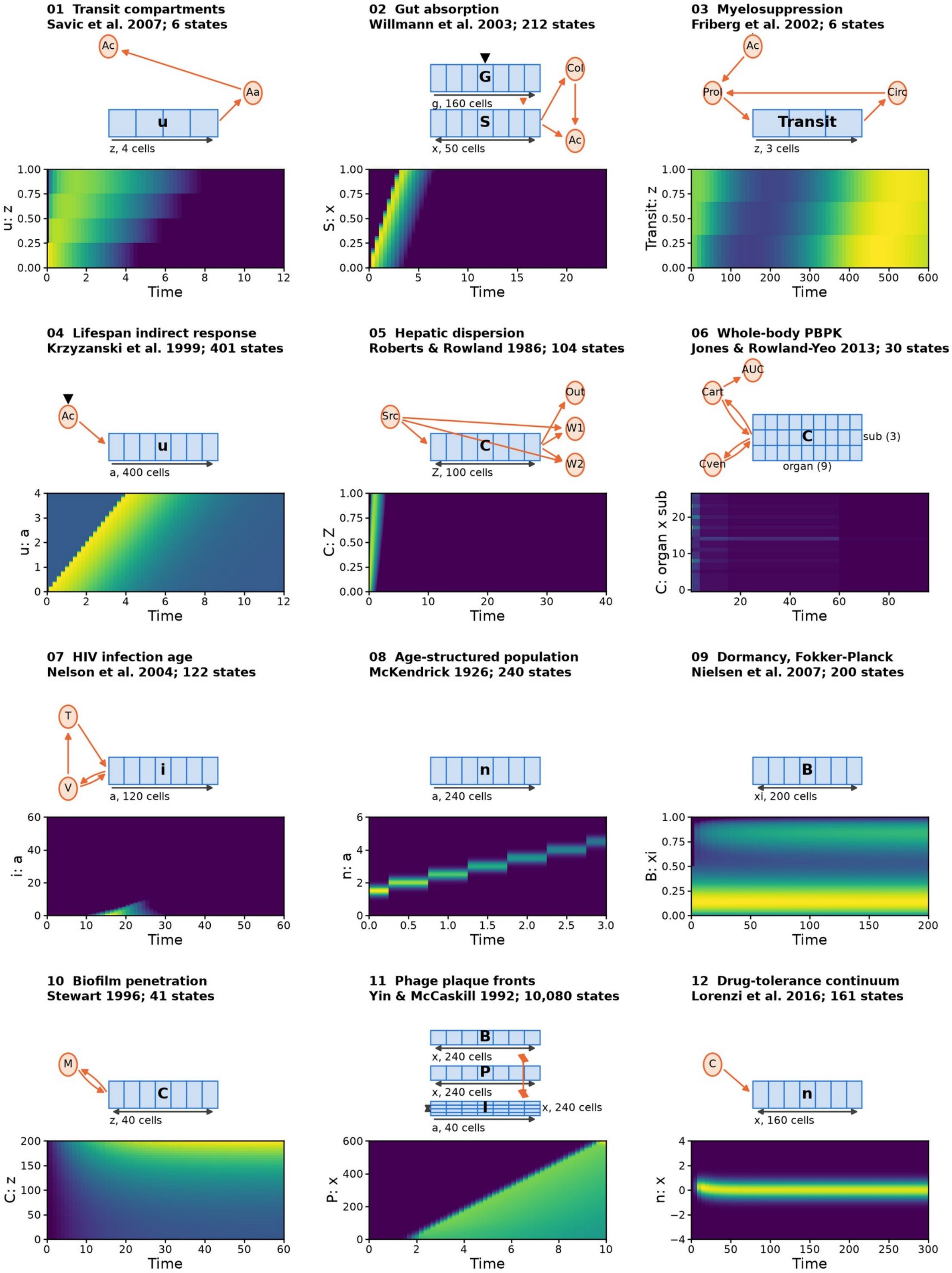

**Figure S1. The 12 reference models.** For each of TenQSP’s tutorials (numbered as in Table S2): above, a schematic of the model’s structure drawn automatically from TenQSP’s description of the model, not by hand (fields as blocks of cells, with an arrow per continuous axis, one-way for age-like axes and two-way for depth, space or traits, labeled with the number of cells; stacked or tabulated blocks for categorical axes; compartments as circles; arrows for the couplings written in the equations; a triangle for a dose); below, the amount of the main field over its first continuous axis (or its categories) and time, from the tutorial’s first run of that model (02: the small intestine; 11: the free phage over space, on the finest grid). The title gives the model’s reference and its number of states.

---

---

### S6 Growth rates and thresholds

This section derives the early growth rate of the influenza model of R1 for any distribution of the eclipse duration, and shows why the shape of that distribution changes the growth rate but not the threshold for growth.

#### The model and its linearization

In the target-cell-limited model of Baccam et al. (2006), target cells $T$ are infected by virus $V$ at rate $\beta TV$. Newly infected cells pass through an eclipse phase in which they produce no virus, then become productively infected cells $I$, which produce virus at rate $p$ per cell and die at rate $\delta$; free virus is cleared at rate $c$. Written with an axis $a$ (time since infection), the eclipse is a field $e(t,a)$:

$$\frac{dT}{dt}=-\beta TV, \frac{\partial e}{\partial t}=\frac{-\partial e}{\partial a}, e(t,0)=\beta TV,$$

$$\frac{dI}{dt}=e(t,\tau)-\delta I, \frac{dV}{dt}=pI-cV.$$

Cells in the eclipse do not die, as in Baccam’s model and in `models/influenza_eclipse.tq`. On one `erlang` cell this is Baccam’s model with a single eclipse compartment left at rate $1/\tau$; on $N$ cells the eclipse duration is Erlang with $N$ stages and mean $\tau$; with the `sharp` scheme it approaches a fixed delay $\tau$ as the grid is refined (Supplement S2), slowly where the delay distribution has a kink (observed orders 0.74–1.33 in S5); on the 200 cells used here the growth rate matched the fixed-delay root to $1.5 \times 10^{-5}$. In general, let the eclipse duration have density $g(s)$ with mean $\tau$, so that a cell infected at time $t-s$ leaves the eclipse at time $t$ with density $g(s)$:

$$\frac{dI}{dt}=\int_0^\infty g(s)\beta T(t-s)V(t-s)ds-\delta I.$$

Early in an infection $T \approx T_0$. Linearizing at the infection-free state and seeking solutions $I,V \propto e^{rt}$ gives $(r+\delta)I=\beta T_0 L(r)V$ and $(r+c)V=pI$, where

$$L(r)=\int_0^\infty e^{-rs} g(s)\,ds$$

is the Laplace transform of the eclipse duration. A nonzero solution exists when

$$(r+\delta)(r+c)=\beta T_0 p L(r). \text{(S6.1)}$$

The early growth rate is the largest real root of (S6.1). The left side increases with $r$ for $r>-\min(c,\delta)$, and the right side decreases, because $L$ is a decreasing function for any distribution; there is therefore exactly one real root in that range.

#### Three eclipse distributions

For the three distributions in Figure 2B:

- one compartment (exponential, Baccam’s model): $L(r)=1/(1+r\tau)$;
- $N$ compartments (Erlang with $N$ stages, mean $\tau$): $L(r)=¿$;
- a fixed delay: $L(r)=e^{-r\tau}$, the limit of the Erlang form as $N\to\infty$.

With the parameters of R1 ($\beta=3.2\times10^{-5}$, $p=4.6\times10^{-2}$, $c=\delta=5.2$ $day^{-1}$, $\tau=0.25$ day, $T_0=4\times10^8$ cells; Baccam et al. 2006), the roots of (S6.1) are 8.52 $day^{-1}$ for one compartment, 7.40 for 2, 6.64 for 5, 6.38 for 10, 6.18 for 40 and 6.11 $day^{-1}$ for a fixed delay: a 1.39-fold range at the same mean eclipse duration. These are the values of Figure 2C. The leading eigenvalue of the Jacobian of TenQSP’s discretized chain models at the infection-free state agreed with them to all printed digits (the fixed delay has no such eigenvalue), and the slope of $\log V$ in simulations agreed to within $4\times10^{-6}$ for the chains and $1.5\times10^{-5}$ for the fixed delay (relative).

#### Why a more dispersed eclipse speeds up early growth

For $r>0$ the function $s\mapsto e^{-rs}$ is convex, so by Jensen’s inequality

$$L(r)=E\left[e^{-rS}\right]\geq e^{-rE[S]}=e^{-r\tau},$$

with equality only when $S$ is not random. Of all distributions with mean $\tau$, a fixed delay therefore has the smallest $L(r)$ at every positive $r$. Within the Erlang family the ordering is complete: $N\log(1+r\tau/N)$ increases with $N$ for $r\tau>0$, so $L(r)$ decreases with $N$ at fixed mean, from $1/(1+r\tau)$ at $N=1$ to $e^{-r\tau}$ in the limit.

A larger $L$ gives a larger root. Write (S6.1) as $F(r)=(r+\delta)(r+c)-\beta T_0 pL(r)=0$, with $F$ increasing in $r$. If $L_1(r)\geq L_2(r)$ for all $r>0$, then at the root $r_2$ of $F_2$ we have $F_1(r_2)\leq 0$, so the root $r_1$ of $F_1$ is at least $r_2$. Hence the early growth rate falls monotonically as the number of eclipse compartments increases, and the fixed delay gives the slowest growth of any eclipse distribution with the same mean.

Biologically, early growth is dominated by the earliest producers. In an exponential phase, a cell that starts producing virus early contributes descendants that themselves start early, and this compounding is weighted by $e^{-rs}$; the cells that leave the eclipse late do not compensate for those that leave it early. A more dispersed eclipse, with the same mean, has more early producers and therefore grows faster. The peak viral load comes correspondingly earlier (day 2.3 with one compartment against 3.2 with a fixed delay; Figure 2E–F).

#### Why the threshold does not depend on the shape

At $r=0$, $L(0)=\int\limits_0^\infty g(s)ds=1$ for every distribution. Equation (S6.1) at $r=0$ reads $c\delta=\beta T_0 p$, that is,

$$R_0=\frac{p\beta T_0}{c\delta}=1, \text{or } T_0=T^{¿}=\frac{c\delta}{p\beta}.$$

Because $F$ is increasing and $F(0)=c\delta(1-R_0)$, the root is positive when $R_0>1$, zero when $R_0=1$ and negative when $R_0<1$, for every eclipse distribution. The shape of the distribution moves the root away from zero but cannot change its sign. This is why the growth-rate curves for all delay shapes in Figure 2D cross zero at the same point, $T_0/T^{¿}=R_0=1$; TenQSP’s leading eigenvalue at $R_0=1$ was below $3\times 10^{-14}$ $\text{day}^{-1}$ for every shape. The same argument shows that below the threshold a more dispersed eclipse makes the decline slower (the root is again larger), but never turns it into growth.

$R_0$ depends on the delay only through quantities that do not involve its shape: in this model, every infected cell eventually leaves the eclipse ($L(0)=1$), and the expected virus produced over its productive life is $p/\delta$. Had eclipse cells died at a constant rate $\mu$, the fraction surviving the eclipse would be $L(\mu)$, which does depend on the shape; the threshold would then change with the number of compartments as well.

#### Generalization

Equation (S6.1) can be rearranged as $1=R_0L(r)\frac{\delta}{r+\delta}\frac{c}{r+c}$: the reproduction number times the Laplace transform of the full generation interval (eclipse, productive life, virus lifetime). This is the Euler–Lotka equation of a renewal process, and the argument above applies to any population that reproduces after a delay: the growth rate depends on the shape of the generation-interval distribution, and the threshold depends only on its total mass. TenQSP’s reference models check the same relation in two other settings:

the growth rate of the McKendrick age-structured population as the root of its Euler–Lotka equation, and the growth rate of HIV infection with an infection-age axis as the root of its renewal equation (Table S2). In pharmacometric models the same holds wherever a transit chain sits inside a loop of self-renewal, for example a proliferating population whose progeny re-enter division after a maturation delay: the number of compartments changes how fast the population grows or declines, but not whether it grows. The argument covers only a real root crossing zero. In a negative feedback loop, such as the rebound feedback of Friberg’s model, stability can instead be lost by a complex pair of roots crossing the imaginary axis (oscillations), and that condition does depend on the shape of the delay.

---

### S7 Estimation experiments

#### TenQSP-fit

TenQSP-fit reads a TenQSP model and a data file in NONMEM’s layout (ID, TIME, DV, AMT, EVID, MDV and covariates). It fits individual or pooled data by maximum likelihood (`optimize`), populations by the first-order conditional estimation method with interaction (FOCE-I; `laplace`), and Bayesian posteriors by the no-U-turn sampler (`nuts`; Hoffman & Gelman 2014). All three use TenQSP’s exact derivatives; the user writes no derivative code. Observations below a limit of quantification are handled by censoring (the M3 method; Beal 2001). Standard errors come from the Hessian of the objective at the estimates (NONMEM’s `MATRIX=R`), and confidence intervals are formed on the scale on which each quantity is estimated (log or logit). Each fit below was started from several points (`starts`), with a fixed seed, and the best converged optimum was kept. The package’s diagnostic methods are outside the scope of this paper; they are described in the TenQSP-fit documentation (https://tenqsp.github.io/tenqsp-fit; version 0.3.0, doi:10.5281/zenodo.24438775).

#### Hidden discretization: simulated transit-absorption studies (Figure 3A–C)

**Truth.** The drug in transit moves along an axis $z \in [0, 1]$ with velocity 1/MTT and dispersion, $\partial_t u = -\partial_z (u/MTT) + \partial_z (d/MTT \, \partial_z u)$, solved with the `sharp` scheme on 200 cells; the drug leaving at $z = 1$ enters an absorption compartment (rate constant ka) and then a one-compartment disposition (CL, V). With $d = 0.02$ the transit time has mean MTT and CV $\sqrt{2d} = 0.20$, the CV of an Erlang chain of 25 compartments, but a longer right tail than that chain (skewness about 0.6, the open-vessel value 0.60 being an approximation for this outflow, against 0.40 for the Erlang chain with the same CV), so no chain matches both its CV and its shape. True values: MTT = 1.5 h, ka = 3 $h^{-1}$, CL = 3 L/h, V = 30 L; dose 100 mg.

**Design.** Twenty studies (seeds 1–20) of 12 subjects each, 11 samples per subject at 0.25, 0.5, 0.75, 1, 1.25, 1.5, 2, 3, 4, 8 and 24 h. The subjects share the true parameters (no inter-individual variability), so the experiment isolates the structural error of the chain from the population model. Each observation carries a combined error, $y = c\left(1 + 0.15\,\varepsilon_1\right) + 0.02\,\varepsilon_2$ mg/L; values below 0.05 mg/L are reported as below the limit of quantification.

**Fits.** Each study was fitted with chains of N = 3, 5, 10, 15, 20, 25, 30, 40 and 60 compartments (the `erlang` scheme on N cells), estimating MTT, ka (bounded to 0.3–100 $h^{-1}$), CL, V and both error terms by `optimize` with 4 starts (seed 1), censoring the values below the limit (M3). That is 180 fits, all of which converged.

**Results.** With chains of 20 or fewer, ka was not separately estimable: in 97 of 100 fits it sat at the chain’s transfer rate N/MTT (to within 1%), where the total delay has the least spread a chain of N can give, indicating that the chain was too short; the split of the delay between MTT and ka carries no information there. The total mean delay MTT + 1/ka was overestimated by 39% with 3 compartments and 13% with 10, and within 7% of the truth for 15 to 60. MTT was overestimated by 27% with a chain of 3 and by 15% with 20, and underestimated by 12% with 60. Clearance was estimated without bias for chains of 10 or more (median ratio 1.00–1.01; 1.25 with a chain of 3) and V within 29%. The chains nearest the truth (N = 25, CV 0.20) gave median ratios within 3% for MTT and 22% for ka. The 95% confidence interval for MTT contained the true value in none of the 20 studies for chains of 5, 10, 15, 40 and 60 compartments, and in all 20 for N = 25. The −2LL was lowest for chains of 25 to 40 in 19 of 20 studies (N = 40 in 10, 30 in 5, 25 in 4; N = 60 in one), and rose by 90 units or more (median 112) for a chain of 10 (CV 0.32) and by more for shorter chains.

**Coverage.** How often the 95% interval contained the true value, over the 20 studies (fits that gave no interval, 1 with N = 15 and 4 with N = 20, count as misses):

| Chain | MTT | ka | CL | V |
| --- | --- | --- | --- | --- |
| N = 3 | 11/20 | 13/20 | 8/20 | 0/20 |
| N = 5 | 0/20 | 20/20 | 19/20 | 1/20 |
| N = 10 | 0/20 | 15/20 | 19/20 | 10/20 |
| N = 15 | 0/20 | 1/20 | 17/20 | 14/20 |
| N = 20 | 3/20 | 14/20 | 12/20 | 15/20 |
| N = 25 | 20/20 | 20/20 | 16/20 | 19/20 |
| N = 30 | 12/20 | 16/20 | 16/20 | 18/20 |
| N = 40 | 0/20 | 1/20 | 16/20 | 18/20 |
| N = 60 | 0/20 | 0/20 | 16/20 | 18/20 |
| Chain chosen by −2LL | 8/20 | 10/20 | 16/20 | 18/20 |
| True structure (dispersion) | 14/20 | 13/20 | 15/20 | 17/20 |

For N ≤ 20, ka sat at N/MTT, so its interval says little about absorption. Even at the chain the data chose, the intervals for MTT and ka covered the truth in half the studies or fewer: selecting the chain by −2LL recovers the correct dispersion but not a structure that yields calibrated intervals.

**Positive control: the true structure** (`checks/transit_dispersion_fits.py`; `results/fig3/dispersion_fits.csv`). Each study was also fitted with the structure that simulated it, transport with dispersion (`sharp`, on 80 cells instead of the 200 of the simulation), estimating MTT, ka (0.3–100 $h^{-1}$), CL, V, the dispersion d ($10^{-4}$–1) and both error terms, by `optimize` from 4 starts (seed 1) with the full checks. A grid check on study 1 gave −2LL −82.48, −82.54 and −82.55 on 20, 40 and 80 cells. All 20 fits converged (about 1 h each on one core with the full checks; the chain fits, with the quick checks, took about 20 s). Median ratios to the truth, with 10th–90th percentiles: total delay MTT + 1/ka 1.01 (0.98–1.06), MTT 0.97 (0.90–1.11), ka 0.87 (0.58–2.34), CL 1.01 (0.98–1.06), V 1.00 (0.95–1.03), d 0.83 (0.59–1.29). The −2LL was within −0.77 to +0.28 units of the best chain’s (median −0.09), so the likelihood does not distinguish the true structure from a well-chosen chain. The checks flagged ka as weakly determined, moving with MTT (correlation 0.99 to 1.00), in 7 fits; the additive error as not determined in 4 (one of them without standard errors) and weakly determined in 2; and two different optima from the 4 starts in 2 fits (the better is reported). Even under the true structure, the 95% intervals covered the truth in 13 to 17 of 20 studies (table above; d in 16), fewer than the 19 expected: with this design the Wald intervals are optimistic along the MTT–ka direction, and the data determine the total delay, CL and V rather than MTT and ka separately.

#### Theophylline (Figure 3D)

**Data.** The public theophylline data (R’s `datasets::Theoph`; Boeckmann et al. 1994): 12 subjects, one oral dose of 3.1–5.9 mg/kg, 11 concentrations each over 25 h.

**Models.** One-compartment disposition with elimination rate constant ke and clearance CL (concentration = ke·A/CL); the dose in mg/kg is read from the data (`D = Dose`). Absorption was first order (ka), or first order after a delay: a chain of N = 1, 2, 3, 5, 10 or 20 transit compartments with estimated mean transit time MTT (the `erlang` scheme on N cells), or transport with an estimated dispersion d (the `sharp` scheme on 20 and on 40 cells).

**Fits.** FOCE-I (`laplace`), 4 starts, seed 1; log-normal inter-individual variability on ka and CL; ke and MTT (and d) fixed effects; additive error.

**Results.**

| Absorption | −2LL | ka median ($h^{-1}$) | CL median (L/h/kg) | MTT (h) |
|---|---|---|---|---|
| First order | 354.0 | 1.62 | 0.0395 | — |
| Chain, N = 1 | 319.1 | 2.84 | 0.0388 | 0.164 |
| N = 2 | 313.7 | 3.12 | 0.0385 | 0.178 |

| | | | | |
|---|---|---|---|---|
| N = 3 | 313.3 | 3.10 | 0.0385 | 0.176 |
| N = 5 | 313.8 | 2.95 | 0.0385 | 0.169 |
| N = 10 | 314.4 | 2.79 | 0.0385 | 0.163 |
| N = 20 | 314.6 | 2.72 | 0.0385 | 0.161 |

A delay improved the fit by 41 units over first-order absorption, but chains of 2 to 20 compartments differed by less than 1.4 units: with sampling every 0.25–0.5 h in the first hours, these data establish a delay of about 10 minutes but not its dispersion.

Transport with an estimated dispersion:

| Grid (cells) | −2LL | ka median ($h^{-1}$) | CL median (L/h/kg) | MTT (h) | d |
|---|---|---|---|---|---|
| 20 | 313.14 | 3.092 | 0.0385 | 0.178 | 0.202 |
| 40 | 313.14 | 3.091 | 0.0385 | 0.178 | 0.204 |

Both fits converged. Doubling the grid changed −2LL by 0.0007 and d by 0.7%; the other estimates agreed to three or more digits, so 20 cells already resolve the model. The fit matched the best chain (−2LL 313.1 against 313.3 for N = 3) with one more parameter, and its d corresponds to a transit-time CV of about 0.57 (closed-vessel dispersion, $CV^2 = 2d - 2d^2(1 - e^{(-1/d)})$), close to the chain of 3 compartments (0.58), one of the two chains that fitted best. The fitted model itself gives the same: a unit dose leaves the axis with mean time MTT and CV 0.570 on both grids (moments of the outflow), against 0.64 from the small-d approximation $\sqrt{(2d)}$. The CV is weakly determined: chains of 2 to 20 compartments (CV 0.71 to 0.22) all came within 1.4 units of the best −2LL, inside the 3.84 units of a 95% likelihood-ratio interval, so the data bound the CV of the delay only to roughly 0.2–0.7 (a profile of d itself was not computed).

**Goodness of fit and precision.** The chain of 3 fitted the data without trend in the individual residuals and with the data’s percentiles inside the simulated intervals (Figure S2). Its standard errors could not be computed because the Hessian of −2LL is not positive definite; −2LL curves downward along a direction combining ka, its between-subject spread and MTT, so the optimizer stopped at a saddle point or short of the minimum, not at a minimum. Its −2LL is therefore an upper bound on the chain of 3’s minimum, which leaves the chain of 3 the best of the chains. This optimum is nonetheless reproducible: all 12 starts (seed 2) reached the same fit, −2LL 313.265. The neighboring chains, within 0.51 units of −2LL, have standard errors and nearly the same estimates:

| Quantity | N = 2: estimate (RSE %) | N = 5: estimate (RSE %) |
|---|---|---|
| ka, median ($h^{-1}$) | 3.12 (34) | 2.95 (32) |
| ka, SD (log scale) | 1.07 (26); shrinkage 2.8% | 1.00 (26); shrinkage 1.1% |
| CL, median (L/h/kg) | 0.0385 (5.7) | 0.0385 (5.7) |
| CL, SD (log scale) | 0.170 (21); shrinkage −1.9% | 0.169 (21); shrinkage −2.1% |
| ke ($h^{-1}$) | 0.0802 (4.0) | 0.0798 (4.0) |
| MTT (h) | 0.178 (13) | 0.169 (12) |
| Additive error (mg/L) | 0.577 (6.8) | 0.577 (6.8) |
| −2LL | 313.74 | 313.77 |

RSE is the standard error relative to the estimate; shrinkage is NONMEM’s SD-based η shrinkage. ka is the least precise quantity and its between-subject spread is large (CV 130–146%), and it lies on the direction that leaves the chain of 3 without standard errors.

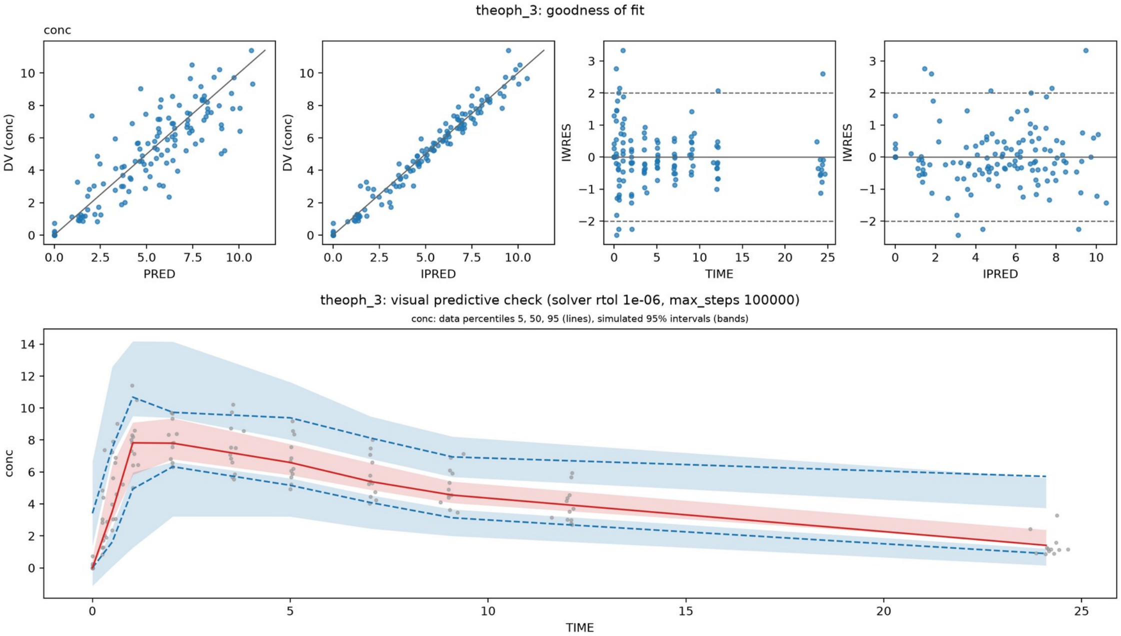

**Figure S2. Goodness of fit of the theophylline data, chain of 3 (FOCE-I).** Top: observations against population (PRED) and individual (IPRED) predictions with the line of identity; individual weighted residuals (IWRES) against time and IPRED, with 0 and ±2. Bottom: visual predictive check, 200 simulated studies: the data’s 5th, 50th and 95th percentiles (lines) and the simulated 95% intervals of the same percentiles (bands). With an additive error the simulated 5th percentile falls below zero before absorption; the data have no such values. Generated by `checks/fit_diagnostics.py`.

#### Friberg’s model fitted as a population model (Figure 3E–F)

**Model.** Friberg’s myelosuppression model (Friberg et al. 2002) with the maturation chain written as an axis of 3 `erlang` cells (Supplement S8): a one-compartment drug (Ac) with a linear effect (slope) on proliferation, mean maturation time MTT and feedback exponent γ.

**Design.** 20 simulated patients at 60, 90 and 120 mg (assigned in turn: 6, 7 and 7 patients), neutrophil counts on days 0, 3, 7, 9, 11, 14, 18 and 21; log-normal inter-individual variability on circ0 and slope (SD 0.3 on the log scale); 15% proportional error; seed 1.

**Fit.** FOCE-I (`laplace`), starting from circ0 = 4, slope = 0.3 (each with a between-patient SD of 0.5 on the log scale), MTT = 80 h, γ = 0.25 and a 20% proportional error.

| Quantity | Truth | Estimate | RSE % | 95% CI | Shrinkage |
|---|---|---|---|---|---|
| circ0, median ($10^9$/L) | 5.0 | 5.27 | 6.2 | 4.67–5.96 | – |
| slope, median | 0.5 | 0.519 | 6.3 | 0.459–0.587 | – |
| MTT (h) | 100 | 102.7 | 1.9 | 98.9–106.6 | – |
| $\gamma$ | 0.17 | 0.175 | 4.6 | 0.160–0.192 | – |
| circ0, SD (log scale) | 0.3 | 0.257 | 17 | 0.184–0.359 | 0.5% |
| slope, SD (log scale) | 0.3 | 0.254 | 19 | 0.174–0.371 | 5.2% |
| Proportional error | 0.15 | 0.143 | 6.5 | 0.126–0.162 | – |

The goodness-of-fit plots show no trend in the individual residuals, and the visual predictive check places the data’s percentiles inside the simulated intervals at every time (Figure S3). Shrinkage is low (eight counts per patient), so the individual plots are informative.

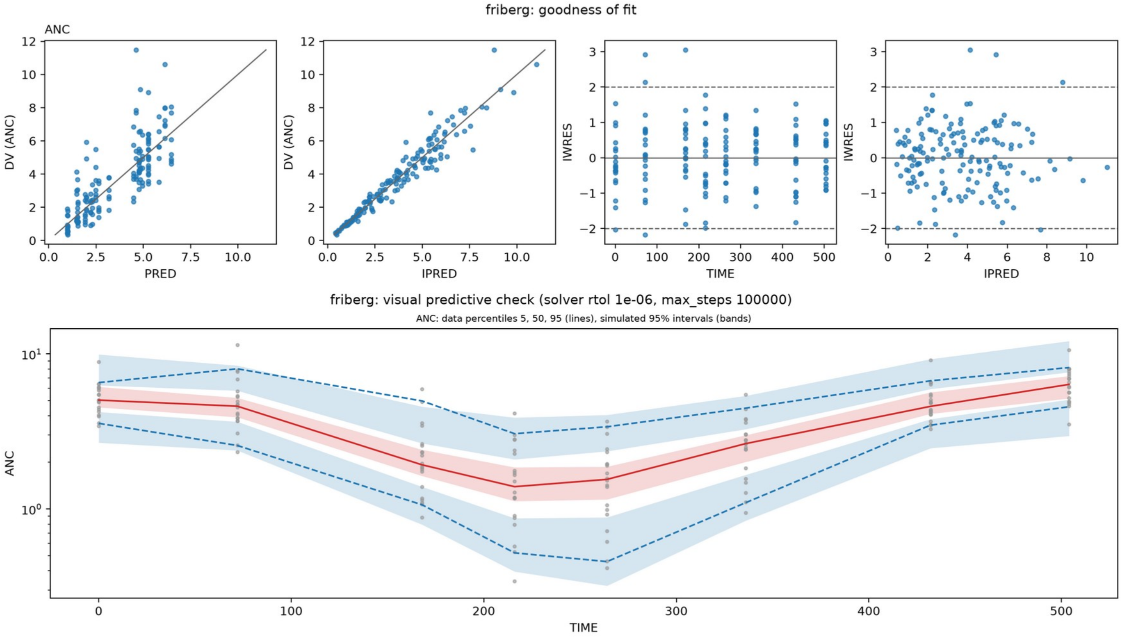

**Figure S3. Goodness of fit of the Friberg model (FOCE-I).** Panels as in Figure S2; the VPC on a log scale. Generated by `checks/fit_diagnostics.py`.

All seven estimates were within 16% of the truth (the variability terms 14–15% low, as expected with 20 patients) and every 95% interval contained the truth. The fit started from the values written in the problem (one start), on a workstation CPU (TenQSP 0.9.1, TenQSP-fit 0.3.0, JAX 0.12.0.1).

**Agreement with NONMEM.** The same data were fitted by NONMEM 7.6 (ADVAN13, TOL=6; FOCE with interaction, METHOD=1 INTER) from the same starting values, with the three maturation cells written out as transit compartments (`checks/nonmem/friberg.ctl` in the paper repository). Both programs reached the same optimum (Table S1): −2LL 296.64 in both (NONMEM’s objective, 2.578, omits $160 \cdot \log 2\pi = 294.061$), and every estimate agreed within 0.06% (largest 0.054%). Standard errors are compared with NONMEM’s R-matrix standard errors (`$COVARIANCE MATRIX=R`), the matrix TenQSP-fit uses; they agreed within 6%. The scale cannot explain the difference (at an optimum the curvature transforms exactly between a parameter and its logarithm), so it is numerical: NONMEM differentiates its objective by finite differences of an ODE solution at TOL=6, TenQSP-fit by central differences of its gradient.

**Table S1. Friberg’s model fitted by TenQSP-fit and by NONMEM (FOCE-I, same data and starts).**

| Quantity | Truth | TenQSP-fit | NONMEM | Difference | SE, TenQSP-fit | SE, NONMEM |
| --- | --- | --- | --- | --- | --- | --- |
| circ0, median ($10^9$/L) | 5.0 | 5.273 | 5.274 | −0.02% | 0.328 | 0.325 |
| slope, median | 0.5 | 0.5190 | 0.5190 | 0.01% | 0.0327 | 0.0328 |
| MTT (h) | 100 | 102.69 | 102.69 | <0.01% | 1.97 | 1.89 |
| $\gamma$ | 0.17 | 0.1753 | 0.1753 | 0.01% | 0.0080 | 0.0076 |
| circ0, SD (log scale) | 0.3 | 0.2572 | 0.2573 | −0.03% | 0.0436 | 0.0438 |
| slope, SD (log scale) | 0.3 | 0.2538 | 0.2536 | 0.05% | 0.0491 | 0.0487 |
| Proportional error | 0.15 | 0.1429 | 0.1430 | −0.01% | 0.0093 | 0.0091 |
| −2LL | | 296.64 | 296.64 | | | |

TenQSP-fit’s SE: estimate × (log upper − log lower)/(2 × 1.96) from its 95% interval; NONMEM’s SD and its SE from OMEGA by the delta method. Generated by `checks/nonmem/friberg_nonmem.py`.

---

### S8 Case-study models

Every model of the paper as the text the scripts read. Models kept as files are in `tenqsp-paper/models/`; the others are built in the scripts named, and are printed here with the grid and values the paper used. Each text below was read back by TenQSP and gives the same model as the scripts (identical `to_text()`); all validate without errors or warnings. Two long comments in the spheroid files are wrapped onto a line of their own. Solver settings, doses and the parameter values changed between runs are given under each model.

#### S8.1 Friberg myelosuppression with maturation as an axis (Figure 1; Figure 3E–F)

`models/friberg_maturation.tq` (6 states):

```
model friberg
# Myelosuppression (Friberg et al. 2002, J Clin Oncol 20:4713) with
maturation written as an
# axis z: three cells of the erlang scheme are the published three
transit compartments.
# Proliferating cells Prol, maturing cells Transit(z), circulating
neutrophils Circ with
# feedback (circ0/Circ)^gamma; a linear drug effect on proliferation
from a one-compartment
# drug. Time in h, drug in mg, counts in 10^9/L. Values as in TenQSP-
```

```
fit's tutorial 4.
axis z in [0, 1] n=3 kind=one_way
param MTT=100, gamma=0.17, circ0=5,
      slope=0.5, CL=1, V=50
ktr = 4/MTT
T_mat = 3/ktr
Conc = Ac/V
E_drug = slope*Conc
field Transit(z)
d_t(Prol) = ktr*Prol*(1 - E_drug)*(circ0/Circ)^gamma
            - ktr*Prol
d_t(Transit) = -d_z(Transit/T_mat)
    at z=0: Transit/T_mat = ktr*Prol
    at z=1: outflow
d_t(Circ) = Transit(z=1)/T_mat - ktr*Circ
d_t(Ac) = -CL/V*Ac
Prol(0) = circ0
Transit(0) = ktr*circ0*T_mat
Circ(0) = circ0
observable ANC = Circ
```

Runs: a 90 mg bolus into `Ac` at time 0 (Figure 1D–E); the population fit of Figure 3E–F uses 60, 90 or 120 mg (Supplement S7). The axis has three cells of width 1/3 crossed at velocity 1/T_mat = ktr/3, so each cell is left at rate ktr, as in the published chain, and the starting density ktr·circ0·T_mat = 3·circ0 puts circ0 in each cell.

#### S8.2 Transit absorption (Savic et al. 2007; Figure 2A)

`models/savic_transit.tq` (6 states with 4 cells):

```
model savic_transit
# Transit absorption (Savic et al. 2007, J Pharmacokinet Pharmacodyn
34:711) with the drug
# in transit written as a field along the fraction of the transit
crossed, z. On n cells
# the erlang scheme is exactly a chain of n transit compartments (n -
1 before the
# absorption compartment's input, rate k_tr = n/MTT). One-compartment
disposition.
# Illustrative values (a dose of 100 mg; MTT 2 h, ka 1.2 /h, CL 3 L/h,
V 10 L).
axis z in [0, 1] n=4 kind=one_way    # fraction of the transit crossed

param MTT=2, ka=1.2, CL=3, V=10

field u(z) units=mg
compartment Aa units=mg              # absorption compartment
compartment Ac units=mg              # central compartment
```

```
d_t(u) = -d_z(u/MTT)
    at z=1: outflow
d_t(Aa) = u(z=1)/MTT - ka*Aa
d_t(Ac) = ka*Aa - CL/V*Ac

u(0) = 100*point(z, at=0.125)        # the dose, in the first cell
observable conc = Ac/V
```

Runs: 4 and 10 cells (`figures/eclipse.py`), the dose placed in the first cell (`point(z, at=0.5/n)`), each compared with the same chain written by hand as n + 2 ODEs.

#### S8.3 Influenza with an eclipse phase (Baccam et al. 2006; Figure 2B–F)

`models/influenza_eclipse.tq` (4 states with 1 cell):

```
model influenza_eclipse
# Target-cell-limited influenza model with an eclipse phase (Baccam et
al. 2006, J Virol
# 80:7590, equations 5-8), the eclipse written as an axis: e(a) is the
density of infected
# cells by time since infection a, which cross the eclipse (mean 1/k =
6 h = 0.25 day) and
# then produce virus. Parameters: the geometric means of Baccam's
Table 3 (delay model);
# T0 = 4e8 cells, fixed in the paper. Time in days, virus in TCID50/mL
of nasal wash.
#
# The eclipse duration has mean 0.25 day whatever the grid. On n cells
the erlang scheme
# makes it Erlang(n) (n = 1 is Baccam's model: a single eclipse
compartment I1 left at
# rate k); `using sharp` on a fine grid makes it a fixed delay of 0.25
day.
axis a in [0, 0.25] n=1 units=day kind=one_way    # time since
infection, in the eclipse

param beta=3.2e-5      # infection rate constant, 1/(TCID50/mL)/day
param p=4.6e-2         # virus production per productive cell,
TCID50/mL/day
param c=5.2            # virus clearance, 1/day
param delta=5.2        # death of productive cells, 1/day
param V0=7.5e-2        # inoculum, TCID50/mL

compartment T units=cells          # uninfected target cells
field e(a) units=cells/day         # infected cells in the eclipse
compartment I units=cells          # productively infected cells
compartment V units=TCID50/mL      # infectious virus
```

```
d_t(T) = -beta*T*V
d_t(e) = -d_a(e)
    at a=0: e = beta*T*V           # new infections enter the eclipse
    at a=0.25: outflow             # and leave it into I
d_t(I) = e(a=0.25) - delta*I
d_t(V) = p*I - c*V

T(0) = 4e8
V(0) = V0
observable log10V = log10(V)
```

Runs (`figures/eclipse.py`, `figures/fig2_runs.py`): the eclipse on n = 1, 2, 3, 5, 10, 20 and 40 cells (an Erlang(n) eclipse duration with mean 0.25 day), and a fixed delay as `using sharp` on 200 cells; rtol $10^{-8}$, atol $10^{-14}$. With one cell the model is Baccam’s equations 5–8 (`checks/baccam2006_reproduction.py`). The threshold is $T^* = c\delta/(p\beta)$; the growth rates of Figure 2D vary T(0) around it.

#### S8.4 Transit absorption with a dispersed delay (R2; Figure 3A–C)

The truth of the simulation study (`figures/transit_fit.py`; 202 states): transport with dispersion on 200 cells, transit-time CV $\sqrt{(2 \cdot \text{disp})} = 0.20$.

```
model transit
axis z in [0, 1] n=200 kind=one_way
param MTT=1.5, ka=3, CL=3, V=30, D=100, disp=0.02
field u(z)
d_t(u) = -d_z(u/MTT) + d_z(disp/MTT*d_z(u))    using sharp
    at z=1: outflow
d_t(Aa) = u(z=1)/MTT - ka*Aa
d_t(Ac) = ka*Aa - CL/V*Ac
u(0) = D*point(z, at=0.0025)
observable conc = Ac/V
```

The fitted models: chains of N transit compartments, N = 3, 5, 10, 15, 20, 25, 30, 40 and 60 (the `erlang` scheme on N cells; N + 2 states), with the dose in the first cell:

```
model transit
axis z in [0, 1] n=N kind=one_way
param MTT=1.5, ka=3, CL=3, V=30, D=100
field u(z)
d_t(u) = -d_z(u/MTT)
    at z=1: outflow
d_t(Aa) = u(z=1)/MTT - ka*Aa
d_t(Ac) = ka*Aa - CL/V*Ac
u(0) = D*point(z, at=0.5/N)
observable conc = Ac/V
```

#### S8.5 Theophylline (Figure 3D)

`figures/fig3_theoph.py`. Concentrations in mg/L, doses in mg/kg; `D` is set for each subject from the data column `Dose`, so the model’s volume is per kg (V = CL/ke). First-order absorption (2 states):

```
model theoph_fo
param ka=1.6, CL=0.04, ke=0.086, D=4
d_t(depot) = -ka*depot
d_t(centr) = ka*depot - ke*centr
depot(0) = D
observable conc = centr*ke/CL
```

Chains of N = 1, 2, 3, 5, 10 and 20 transit compartments (N + 2 states):

```
model theoph_chainN
axis z in [0, 1] n=N kind=one_way
param MTT=0.3, ka=1.6, CL=0.04, ke=0.086, D=4
field u(z)
d_t(u) = -d_z(u/MTT)
    at z=1: outflow
d_t(depot) = u(z=1)/MTT - ka*depot
d_t(centr) = ka*depot - ke*centr
u(0) = D*point(z, at=0.5/N)
observable conc = centr*ke/CL
```

Transport with an estimated dispersion, fitted on N = 20 and 40 cells (the grid check of R2; N + 2 states):

```
model theoph_dispN
axis z in [0, 1] n=N kind=one_way
param MTT=0.3, disp=0.15, ka=1.6, CL=0.04, ke=0.086, D=4
field u(z)
d_t(u) = -d_z(u/MTT) + d_z(disp/MTT*d_z(u))    using sharp
    at z=1: outflow
d_t(depot) = u(z=1)/MTT - ka*depot
d_t(centr) = ka*depot - ke*centr
u(0) = D*point(z, at=0.5/N)
observable conc = centr*ke/CL
```

#### S8.6 Whole-body PBPK as one field (Figure 5)

`models/pbpk_wholebody.tq` (30 states: 27 in the field, the two blood pools and AUC):

```
model pbpk_wholebody
# Whole-body permeability-limited PBPK model (TenQSP tutorial 6): the
drug as one field
# C(organ, sub) of concentrations over 9 organs x 3 spaces (vascular,
interstitial,
# cellular), with arterial and venous blood pools as hub compartments.
```

```
Passive exchange
# across the membranes (PS1, PS2), cells at Kp times the interstitium
at equilibrium,
# metabolism in the liver cells on the unbound drug (fu CLint), gut
and spleen draining into
# the liver. Illustrative values of adult-human magnitude (organ
volumes and flows in the
# range of Brown et al. 1997; cardiac output 300 L/h), not a
particular drug. Time in h,
# volumes in L, amounts in mg.
axis organ categorical [lung, brain, heart, muscle, adipose, kidney,
gut, spleen, liver]
axis sub categorical [vascular, interstitial, cellular]

param Vorg[organ]  = {lung: 1.2, brain: 1.4, heart: 0.33, muscle: 29,
adipose: 15,
                      kidney: 0.31, gut: 1.2, spleen: 0.19, liver:
1.8}          # L
param frac[sub]    = {vascular: 0.05, interstitial: 0.15, cellular:
0.8}
param Kp[organ]    = {lung: 1, brain: 0.5, heart: 2, muscle: 1.5,
adipose: 5, kidney: 2,
                      gut: 2, spleen: 1.5, liver: 3}
param Q_art[organ] = {lung: 0, brain: 45, heart: 15, muscle: 60,
adipose: 15, kidney: 70,
                      gut: 65, spleen: 10, liver: 20}
# L/h
param Q_ven[organ] = {lung: 0, brain: 45, heart: 15, muscle: 60,
adipose: 15, kidney: 70,
                      gut: 0, spleen: 0, liver: 95}
param Q_gut=65, Q_spleen=10, Q_CO=300, V_art=1.7, V_ven=3.4
param PS1=50, PS2=10, CLint=30, fu=0.5

V(organ, sub) = Vorg[organ]*frac[sub]
field C(organ, sub) weights=V                    # concentrations
(mg/L); amount = C x V
compartment Cart volume=V_art                    # arterial blood
compartment Cven volume=V_ven                    # venous blood

transitions X on sub:                            # exchange across the
membranes
    vascular -> interstitial = PS1
    interstitial -> vascular = PS1
    interstitial -> cellular = PS2
    cellular -> interstitial = PS2/Kp[organ]
transitions portal on organ: gut -> liver = Q_gut, spleen -> liver =
Q_spleen

flux J_art:  Cart -> C[sub=vascular]              = Q_art[organ]*Cart
# mg/h
```

```
flux J_ven:  C[sub=vascular] -> Cven              = Q_ven[organ]*C
flux J_lung: Cven -> C[organ=lung, sub=vascular]  = Q_CO*Cven
flux J_out:  C[organ=lung, sub=vascular] -> Cart  = Q_CO*C

d_t(C)                            = trans_sub(X, C)
d_t(C[sub=vascular])              = trans_organ(portal, C) + (J_art -
J_ven)/V
d_t(C[organ=lung, sub=vascular])  = (J_lung - J_out)/V
d_t(C[organ=liver, sub=cellular]) = -fu*CLint/Kp[organ]*C/V        #
metabolism

d_t(Cart) = (J_out - sum_organ(J_art))/V_art
d_t(Cven) = (sum_organ(J_ven) - J_lung)/V_ven
d_t(AUC)  = Cart

observable in_tissues = sum_organ(sum_sub(C))    # an amount (mg):
sums use the weights
```

Runs (`figures/fig5_runs.py`; rtol $10^{-10}$, atol $10^{-12}$): 100 mg as an intravenous bolus into `Cven` at time 0 (Figure 5B–C); an infusion of 10 mg/h into `Cven` for the steady state and the tissue-to-plasma ratios; and the same infusion with PS1 = PS2 = 3, 10, 30, 100, 300 and 1,000 L/h for the hepatic clearance against permeability (Figure 5D). The reference is the same model written by hand as 29 ODEs, nine organs × three spaces and the two blood pools (`figures/pbpk.py`); the series formula for hepatic clearance is in the same file.

**Notes.** The organ volumes and flows are of adult-human magnitude (Brown et al. 1997) and describe no particular drug. Adding an organ or a tissue space requires changing only one axis and its parameter tables rather than dozens of equations.

#### S8.7 The tumor spheroid (R5; Figure 6)

**The published model.** `models/spheroid_lorz2015.tq` (Lorz et al. 2015; 4,120 states on 40 × 100 cells):

```
model spheroid_lorz2015
# Lorz A, Lorenzi T, Clairambault J, Escargueil A, Perthame B. Bull
Math Biol 2015;77:1-22.
# Cancer cells n over the distance from the center r and a resistance
level x, both
# normalized to [0, 1]; nutrient s, a cytotoxic drug c1 and a
cytostatic drug c2 diffuse in
# from the surface. Dimensionless.
axis r in [0, 1] n=40 geometry=spherical    # distance from the center
axis x in [0, 1] n=100                          # resistance level (1:
the most resistant)
```

```
param mu2=10, sig_s=0.2, sig_c=0.2, g_s=1, g_c=1  # eq 2.12
param s1=0.3, C1=0, C2=0                          # the surface:
nutrient, the two drugs
param eps=0.001                                   # relaxation time of
s, c1, c2 (the paper: 0)

field n(r, x)
field s(r)
field c1(r)
field c2(r)

p = 0.1 + (1 - x)                                 # proliferation (eq
2.11)
d = 3 + 1.5*(1 - x)^2                             # death from
competition
mu1 = 0.01 + (1 - x)^2                            # killing by the
cytotoxic drug
rho = int_x(n)                                    # local density
Ds = sig_s/eps
Dc = sig_c/eps

d_t(n) = (p*s/(1 + mu2*c2) - d*rho - mu1*c1)*n
d_t(s) = d_r(Ds*d_r(s)) - (g_s + int_x(p*n))/eps*s
    at r=1: s = s1
d_t(c1) = d_r(Dc*d_r(c1)) - (g_c + int_x(mu1*n))/eps*c1
    at r=1: c1 = C1
d_t(c2) = d_r(Dc*d_r(c2)) - (g_c + mu2*rho)/eps*c2
    at r=1: c2 = C2

n(0) = 0.1*exp(-(x - 0.5)^2/0.005)                # eq 2.9 (C0 = 0.1)
s(0) = s1
c1(0) = C1
c2(0) = C2

observable total = int_r(rho)
```

**The case-study model.** `models/spheroid_pk.tq` (4,122 states): the drugs at the surface come from plasma compartments, the cytotoxic kill saturates (1/EC50 = `isat`), and the drugs have their own relaxation time `epsd`, which sets how fast they penetrate.

```
model spheroid_pk
# The spheroid of Lorz et al. 2015 (Bull Math Biol 77:1-22;
models/spheroid_lorz2015.tq) with
# the drug supplied from plasma: one-compartment plasma levels P1, P2
(elimination k1, k2)
# hold the surface, a saturable (Emax) cytotoxic kill with 1/EC50 =
isat (0: the paper's
# linear kill), and a separate relaxation time epsd for the drugs,
which sets how fast they
```

```
# penetrate. Dimensionless.
axis r in [0, 1] n=40 geometry=spherical    # distance from the center
axis x in [0, 1] n=100                          # resistance level (1:
the most resistant)

param mu2=10, sig_s=0.2, sig_c=0.2, g_s=1, g_c=1  # eq 2.12
param s1=0.3                                      # nutrient at the
surface
param k1=0.7, k2=0.7                              # elimination from
plasma (half-life 1)
param isat=0                                      # 1/EC50 of the
cytotoxic drug (0: linear)
param eps=0.001                                   # relaxation time of
s (the paper: 0)
# relaxation time of c1, c2: how fast the drug penetrates
param epsd=1

field n(r, x)
field s(r)
field c1(r)
field c2(r)

p = 0.1 + (1 - x)                                 # proliferation (eq
2.11)
d = 3 + 1.5*(1 - x)^2                             # death from
competition
mu1 = 0.01 + (1 - x)^2                            # killing by the
cytotoxic drug
rho = int_x(n)                                    # local density
Ds = sig_s/eps
Dc = sig_c/epsd

kill = mu1*c1/(1 + isat*c1)                       # saturable (Emax)
killing
d_t(n) = (p*s/(1 + mu2*c2) - d*rho - kill)*n
d_t(s) = d_r(Ds*d_r(s)) - (g_s + int_x(p*n))/eps*s
    at r=1: s = s1
d_t(c1) = d_r(Dc*d_r(c1)) - (g_c + int_x(mu1*n))/epsd*c1
    at r=1: c1 = P1                               # the surface sees
the plasma level
d_t(c2) = d_r(Dc*d_r(c2)) - (g_c + mu2*rho)/epsd*c2
    at r=1: c2 = P2
d_t(P1) = -k1*P1                                  # plasma: the
cytotoxic drug
d_t(P2) = -k2*P2                                  # plasma: the
cytostatic drug

n(0) = 0.1*exp(-(x - 0.5)^2/0.005)                # eq 2.9 (C0 = 0.1)
s(0) = s1
```

```
observable total = int_r(rho)
observable mean_x = int_r(int_x(x*n))/int_r(rho)
```

**The model without depth** it is compared with, `models/spheroid_nodepth.tq` (102 states). Its `total` is a density, whereas the full model’s is the amount in the unit sphere; Figure 6C compares mean densities (the full model’s total divided by $4\pi/3$):

```
model spheroid_nodepth
# models/spheroid_pk.tq without the depth axis: every cell sees the
surface nutrient and the
# plasma drug.
axis x in [0, 1] n=100
param mu2=10, s1=0.3, k1=0.7, k2=0.7, isat=0
field n(x)
p = 0.1 + (1 - x)
d = 3 + 1.5*(1 - x)^2
mu1 = 0.01 + (1 - x)^2
rho = int_x(n)
kill = mu1*P1/(1 + isat*P1)
d_t(n) = (p*s1/(1 + mu2*P2) - d*rho - kill)*n
d_t(P1) = -k1*P1
d_t(P2) = -k2*P2
n(0) = 0.1*exp(-(x - 0.5)^2/0.005)
observable total = rho
observable mean_x = int_x(x*n)/rho
```

For the derivatives of Figure 6F, two lines are added to `spheroid_pk.tq`, so that the solver integrates the area under the burden and under the log burden (4,124 states):

```
d_t(auc) = int_r(rho)            # the area under the burden curve
d_t(auclog) = log(int_r(rho))    # the area under the log burden
```

Runs (`figures/spheroid.py`, `fig7_runs.py`, `fig7_gradients.py`): grid 40 × 100 (20 × 50 with `--quick`); a course of length 1,000; the same average plasma level of the cytotoxic drug (2) for every schedule, as an infusion at 1.4 or a bolus of $1.4\cdot\tau$ into `P1` every $\tau = 7$ or 21 (143 or 48 doses); the cytostatic drug is not given (`P2` stays 0); `isat` = 0 (the paper’s linear kill), 0.25 (EC50 = 4) and 1 (EC50 = 1); `epsd` = 1, and 0.1 and 5 for fast and slow penetration; rtol $10^{-6}$, atol $10^{-25}$.

**Notes.**

*Reproducing the paper* (`checks/lorz2015_reproduction.py`). The published nutrient and drug profiles correspond to a planar geometry: run on a planar axis, the model gives the paper’s nutrient level at the center (about 0.063 in its Figure 2) and its cytotoxic-drug level at the center (about 0.21), and the resistance level selected at each depth (about 0.43 at the center and 0.22 at the surface, as in its Figure 1) lies within 0.01 of the root of the paper’s closed-form condition $R(x) = 0$ (its equations 3.3–3.4). In a true sphere the center receives more than twice as much nutrient, and the selected levels again lie on the roots.

*Grid convergence* (`checks/spheroid_grids.py`). The nine runs with the depth axis were repeated on $20 \times 50$, $40 \times 100$, $80 \times 200$, $80 \times 100$ and $40 \times 200$ cells. With a saturable kill, the paper’s $40 \times 100$ grid was within 2.4% (deepest response), 0.7% (final burden) and $2 \times 10^{-4}$ (mean resistance) of the $80 \times 200$ grid; with the linear kill, whose burden falls to about $10^{-11}$, within 5.1% and 6.0%. Accuracy depended on the resolution of the resistance axis but not on that of depth: $40 \times 200$ cells came within 1.3% of $80 \times 200$ in every run, whereas $80 \times 100$ was no closer than $40 \times 100$. On $20 \times 50$ cells the differences reached 31%. Over the sequence $20 \times 50$, $40 \times 100$ and $80 \times 200$ the observed order was 2 (1.9–2.1 for the burden, except 3.1 in one run whose differences are at round-off; 1.6–2.0 for the mean resistance), and the Richardson-extrapolated values put the $40 \times 100$ grid within about 8% for the linear kill, 3.2% for the saturable kill and $2.4 \times 10^{-4}$ for the mean resistance. The resistance axis has no operator (pure selection, no flux along x): its grid enters only through the cell-center coefficients and the cell averages of the initial tails, which is why it, and not depth, sets the accuracy.

*Whole cells* (`checks/spheroid_cells.py`; `results/spheroid_cells/cells.csv`). The model has no mutation, so every resistance level at the end is present at the start in the Gaussian tails of $n(0)$, and a continuous density can fall far below one cell and grow back. For a spheroid of $N_0$ cells, one cell is the amount $TOTAL_0/N_0$ in the units of `total` ($TOTAL_0 = 0.1 \cdot \sqrt{(0.005\pi)} \cdot 4\pi/3$, the amount at the start). The nine runs were repeated for $N_0 = 10^5$ and $10^6$ with two changes to `models/spheroid_pk.tq`: the initial profile was lowered by the density of one cell in one resistance cell and clipped at zero, `n(0) = max(0.1*exp(-(x - 0.5)^2/0.005) - n1, 0)`, which removes the tails that hold less than one cell; and the line `extinction tumor: n below <one cell>` makes the whole tumor an extinction group, set to zero (and kept there) once its amount falls below one cell. Results (deepest response, burden and mean resistance at the end; the continuous run in brackets):

| Kill | Schedule | $10^5$ cells | $10^6$ cells | Continuous |
|---|---|---|---|---|
| Linear | all three | eradicated | eradicated | lowest 1.3–2.9 $\times 10^{-11}$, regrows to 1.5–1.9 $\times 10^{-8}$ (resistance 0.88) |
| EC50 4 | infusion | eradicated | eradicated | lowest $2.3 \times 10^{-7}$, end 0.012 (0.84) |
| EC50 4 | every 7 | end 0.0074 (0.71) | end 0.014 (0.73) | end 0.030 (0.80) |
| EC50 4 | every 21 | end 0.051 (0.69) | end 0.053 (0.70) | end 0.055 (0.71) |
| EC50 1 | infusion | end 0.042 (0.69) | end 0.045 (0.71) | end 0.048 (0.73) |
| EC50 1 | every 7 | end 0.063 (0.66) | end 0.063 (0.67) | end 0.064 (0.67) |
| EC50 | every | end 0.104 | end 0.104 | end 0.104 (0.52) |

| | | | |
|---|---|---|---|
| 1 | 21 | (0.52) | (0.52) |

The deepest responses of the surviving runs agreed with the continuous ones within 22%. Results that held: with each saturable kill the ranking of the schedules by the burden at the end, and with EC50 = 1 the selection of the most resistant cells by the infusion. Results that did not hold: the regrowth under the linear kill and under the EC50 4 infusion, which came from fractions of a cell, and the mean resistance after a bolus every 7 with EC50 4 (0.71–0.73 instead of 0.80).

*Tolerances* (`checks/spheroid_tolerance.py`). Pure selection amplifies the far tails of the resistance distribution, from which relapse grows (cells that start near $2 \times 10^{-23}$ at full resistance). With atol $10^{-9}$ the tails were not controlled and the linear-kill run went negative. From atol $10^{-15}$ down, the results did not change ($10^{-15}$, $10^{-20}$ and $10^{-28}$ against the paper’s $10^{-25}$, on the paper’s grid; end burden within $4.6 \times 10^{-4}$, relative, for the linear kill and $1.0 \times 10^{-5}$ with a saturable kill; `results/spheroid_tolerance/tolerance_full.csv`): the tails grow linearly on the time scales of the bulk, so their relative accuracy survives an absolute tolerance far above them, and what must be resolved is the deepest response (about $10^{-11}$). The paper’s runs keep $10^{-25}$; rtol $10^{-8}$ instead of $10^{-6}$ changed the end burden by at most $2.7 \times 10^{-6}$ (relative).

*Derivatives against finite differences* (`checks/spheroid_gradients_vs_fd.py`; `results/fig6_quick/fd_check.csv`). On the $20 \times 50$ grid, the reverse-mode (replay) derivatives of the four objectives with respect to the time and the amount of doses 1, 24, 44, 46 and 48 (bolus every 21, EC50 4) were compared with finite differences of scipy runs at rtol $10^{-9}$: central differences with a step of 0.5 time units and 1% of the amount, and for dose 1, which sits at $t = 0$ and can only move later, a one-sided difference with a step of 0.004. All 40 agreed within the bound of $2 \times 10^{-3}$ (median $2.5 \times 10^{-5}$; at most $3.3 \times 10^{-4}$ for the central differences and $1.6 \times 10^{-3}$ for the one-sided one, whose error is first order in the step).

*Derivatives of a mean over time.* A mean over output times is a sampled approximation: where the burden has kinks at doses, its derivative with respect to the dose times depends on where the doses fall between the samples. The mean burden was therefore computed exactly, as the integral of the burden carried as an extra state (the two lines above).

---

### S9 Performance

#### Hardware, software and timing

All times were measured on one workstation: an AMD EPYC 7502 processor (32 cores, 64 hardware threads), 125 GB of memory and an NVIDIA RTX

A6000 GPU (48 GB), under Ubuntu 20.04 (Linux 5.15). All measurements used TenQSP 0.9.1 with JAX 0.12.0.1 and Python 3.12.15, with the CUDA build of JAX on the GPU.

Each model was run in its own process (`tables/tableS3_runs.py`). A solve was timed at its first call, which for JAX includes compilation, and then as the best of three further calls (one call above 2,000 states). The gradient is `jax.grad` of a least-squares objective (the sum of squares of the model’s outputs at its 8 to 24 output times) with respect to 4 or 5 parameters per model; TenQSP chose forward-mode sensitivities for every model in the table. Memory is the peak resident memory of the process. All times are wall-clock seconds. The one-minute load average of the machine was recorded at the start of every measurement: 2.2–5.8 for the single runs and 1.5–12.0 for the batches (1.5 for those on the GPU), on 64 hardware threads (the batches over 64 threads raise the load for the measurements that follow them); the spheroid batch over 64 threads, the case most sensitive to other work, started at a load of 1.9. Times below about 0.2 s varied between repeated runs of the same script, so the table’s small-model times are indicative only. The scipy and JAX backends agreed to within $5 \times 10^{-7}$ (relative) for every model, and to $2 \times 10^{-12}$ for the spheroid on the finest grid.

Virtual populations (`tables/tableS3_batches.py`) drew each member’s parameters from a log-normal distribution with SD 0.3 on the log scale around the model’s values (random seed 0): 1,024 members for the Friberg and PBPK models, 64 for the spheroid, with the outputs computed without derivatives. Four ways of running them were compared: one compiled call per member (the mean over 16 members, 4 for the spheroid); all members in one batched call (`jax.vmap`) on one core; the same call split over 64 hardware threads (`jax.shard_map`); and the batched call on the GPU. Batched times are those of a second call, after the first had compiled.

#### Results

Small pharmacometric models solved in 0.01–0.05 s with JAX after a one-time compilation of 1.1–1.9 s, and their gradients took 0.4 to 3.6 times as long as a solve (Friberg: 0.009 s for a solve, 0.012 s for the gradient with respect to 4 parameters). Cost grew with size: the spheroid took 7.4 s (scipy) at 282 states, 87 s at 4,122 and 712 s at 16,242, with JAX within 1.1–1.8 times scipy, and its gradients cost 2.2–2.6 solves. These ratios compare a gradient with an ordinary solve, which takes a different code path from the differentiable function behind the gradient; they say what a gradient costs relative to a simulation of the same model, not how much of the gradient’s time goes to derivatives. Peak memory stayed at or below 1.0 GB up to 4,122 states and was 2.9 GB at 16,242. Reverse-mode derivatives through long dosing courses need far more: 77 GB for the 96 dose derivatives of the spheroid at 4,122 states (R5). The only exception to the rule that a gradient costs a few solves was the `sharp` transport scheme, whose gradient took 15 solves (15 s against 1.0 s at 202 states; Figure S4A).

Batching helped most for small models. For the Friberg model a batch took 0.0037 s per member on one core against 0.0083 s for one call per member (2.2-fold), 0.0015 s over 64 threads (5.5-fold) and 0.00022 s on the GPU (39-fold); for the PBPK model the gains were 1.4-, 5.8- and 26-fold. Against the best CPU option (one batch over 64 threads), the GPU was 7.0-fold faster for the Friberg model and 4.4-fold for the PBPK model. For the spheroid (282 states, 64 members), the GPU batch took 3.5 s per member against 11.9 s for single calls (3.4-fold) and 9.5 s for a batch on one core (2.8-fold); that batch gained little over single calls (1.2-fold), because a batched solve proceeds at the pace of its stiffest member, and splitting it over 64 threads made it slower (34.7 s). Above 250 states on a CPU, TenQSP factorizes the solver’s matrices with SuperLU outside JAX, on one thread, so the threads of a batch wait for each other; small models, whose linear algebra stays inside JAX, gained 5–6-fold on 64 threads. For models of a few hundred states or more we therefore recommend batching on one core or on a GPU. Compilation is paid once per model structure: changing parameter values, dose amounts or dose times does not recompile.

**Failed members.** In each spheroid batch (on one core, over 64 threads and on the GPU), one of the 64 members returned no result; the Friberg and PBPK batches had no failures. Solved one at a time with the same settings, the same function of the parameters failed for exactly two members, numbers 22 and 58 (TenQSP 0.9.1, JAX 0.12.0.1; `checks/spheroid_members.py`, `results/tableS3/spheroid_members.csv`): the BDF step size fell below the spacing of floating-point numbers. These are the two draws with the largest kill rate k1 (1.16 and 1.13, against 0.70 at the typical values; the other three parameters were within the range of the rest of the population). Which of the two failed in the batches cannot be told from the stored results, since a batched solve takes different steps from single ones. Neither failure reflects a problem with the model: the scipy backend, which retries a failing segment with Radau IIA, solved both (same file), and member 22 also ran through TenQSP’s ordinary JAX solve. For member 58 the JAX solver stopped and named the likely cause: the first dose raises the plasma drug by 29 while the absolute tolerance is $10^{-25}$, far below the rounding error of such a jump (it suggested atol $\geq 3 \times 10^{-13}$; TenQSP’s known issue `jax-large-dose-tiny-atol`). The failure is therefore attributable to the extreme atol; S8 shows that $10^{-15}$ would have sufficed. The JAX backend has no Radau fallback inside a batched call, so a member that needs one returns NaN with its status rather than a wrong value, and a user can re-solve such members with the scipy backend.

**Table S3. Performance.** One run of each model on each backend, and the gradient of a least-squares objective. Wall-clock seconds; JAX times after compilation, with the first call (including compilation) in brackets. TenQSP 0.9.1, JAX 0.12.0.1 on the CPU. Times below about 0.2 s vary by up to a factor of 2 between runs (S9).

| Model | Figure | States | scipy solve (s) | JAX solve (s) (first call) | Gradient (s) | Gradient / JAX solve | Peak memory (GB) | Backends differ by |
|---|---|---:|---:|---:|---:|---:|---:|---:|
| Two-compartment oral PK, 2 doses | – | 3 | 0.079 | 0.024 (1.1) | 0.010 | 0.4 | 0.6 | $4 \times 10^{-15}$ |
| Friberg myelosuppression, 3 maturation cells | 1, 3 | 6 | 0.037 | 0.009 (1.5) | 0.012 | 1.3 | 0.7 | $4 \times 10^{-16}$ |
| Transit absorption, chain of 25 | 3 | 27 | 0.15 | 0.023 (1.4) | 0.038 | 1.7 | 0.7 | $2 \times 10^{-15}$ |
| Whole-body PBPK, 9 organs × 3 spaces | 5 | 30 | 0.11 | 0.023 (1.9) | 0.067 | 2.9 | 0.7 | $5 \times 10^{-15}$ |
| Influenza, eclipse on 40 cells | 2 | 43 | 0.27 | 0.049 (1.4) | 0.17 | 3.6 | 0.7 | $2 \times 10^{-9}$ |
| Transit with dispersion, 200 cells (`sharp`) | 3 | 202 | 0.55 | 1.0 (2.7) | 15 | 14.8 | 0.7 | $5 \times 10^{-7}$ |
| Tumor spheroid, 10 × 25 cells | 6 | 282 | 7.4 | 13 (16) | 28 | 2.2 | 0.8 | $1 \times 10^{-10}$ |
| Tumor spheroid, 20 × 50 cells | 6 | 1,062 | 15 | 23 (26) | 60 | 2.6 | 0.8 | $2 \times 10^{-12}$ |
| Tumor spheroid, 40 × 100 cells | 6 | 4,122 | 87 | 106 (111) | 271 | 2.5 | 1.0 | $1 \times 10^{-12}$ |
| Tumor spheroid, 80 × 200 cells | 6 | 16,242 | 712 | 792 (792) | 1,934 | 2.4 | 2.9 | $2 \times 10^{-12}$ |

Virtual populations, seconds per member:

| Model | States | Members | One call per member (1 core) | One batch (1 core) | One batch (64 threads) | One batch (GPU) |
|:---|---:|---:|---:|---:|---:|---:|
| Friberg myelosuppression | 6 | 1,024 | 0.0083 | 0.0037 | 0.0015 | 0.00022 |
| Whole-body PBPK | 30 | 1,024 | 0.015 | 0.010 | 0.0025 | 0.00056 |
| Tumor spheroid, 10 × 25 cells | 282 | 64 | 12 | 9.5 | 35 | 3.5 |

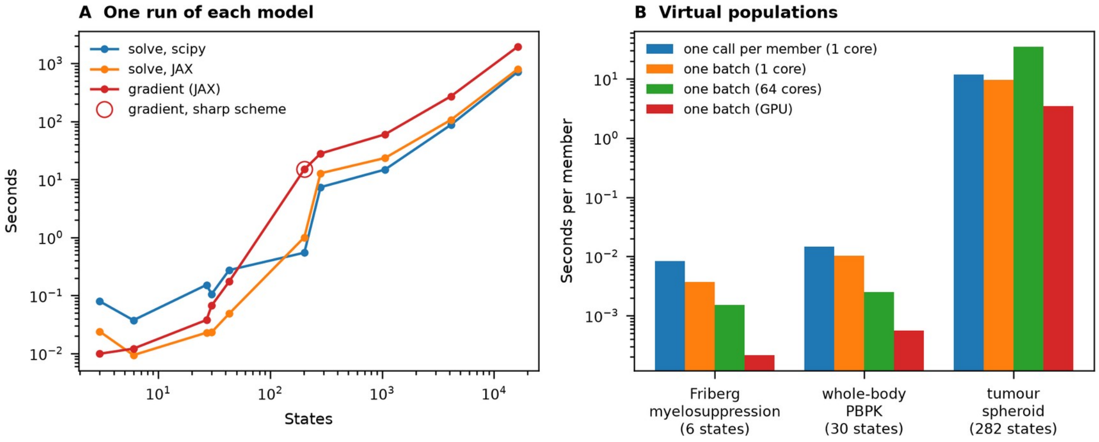

**Figure S4. Computational cost.** (A) Time of one solve (scipy and JAX, after compilation) and of one gradient against the number of states, for the models of Table S3; the open circle marks the gradient of the `sharp` transport scheme. (B) Time per member of a virtual population for three models, by how the population is run: one call per member on one core, one batch on one core, one batch over 64 threads, one batch on the GPU (log scale).

---

### S10 Reproducibility

The scripts, model files and stored results are in the `tenqsp-paper` repository (doi:10.5281/zenodo.24547876), version v1.0. Each figure and table is regenerated by one command; a figure script draws from the stored results in seconds, and a run script recomputes them. The run times below were measured on the workstation of S9 and are approximate. Scripts and result folders carry the paper’s figure and table numbers.

**Environment.** Python 3.12 or later (TenQSP requires Python ≥ 3.12). TenQSP 0.9.1 with its dependencies JAX, NumPy, SciPy, SymPy, Diffrax, Lineax and Equinox; TenQSP-fit 0.3.0; matplotlib for the figures; pandoc for the Word copy of Table 1. Install with `python -m pip install -r requirements.txt`. The Table S3 measurements used JAX 0.12.0.1, with its CUDA build on the GPU.

| Item | Command (run scripts first, then the drawing script) | Time |
| --- | --- | --- |
| Figure 1 | `python figures/fig1_concept.py` | under 1 min |
| Figure 2 | `python figures/fig2_runs.py`; `python figures/fig2_transit.py`; `python checks/implied_r0.py` (implied $R_0$) | under 1 min; seconds; seconds |
| Figure 3 | `python figures/fig3_runs.py` (A–C); `python figures/fig3_theoph.py` (D, chains); `python figures/fig3_theoph.py --dispersion` (D, transport with dispersion); `python figures/fig3_friberg.py` (E–F); `python figures/fig3_estimation.py`; `python checks/transit_dispersion_fits.py` (the true structure fitted to the 20 | about 10 min on 16 processes; about 3 min; about 35 min; about 1 min; seconds; about 10 min on 20 |

| | | |
|---|---|---|
| | studies, S7) | cores |
| Figures S2–S3 | `python checks/fit_diagnostics.py` | about 10 min |
| Figure 4, Table S2 | `python tables/tableS2_runs.py`; `python tables/tableS2_verification.py`; `python figures/fig4_verification.py` | about 5 min; seconds; seconds |
| Figure 5 | `python figures/fig5_runs.py`; `python figures/fig5_pbpk.py` | about 1 min; seconds |
| Figure 6 | `python figures/fig6_runs.py`; `python figures/fig6_gradients.py`; `python figures/fig6_spheroid.py` | about 3 min on 8 cores; about 25 min and 80 GB of memory; seconds |
| Table 1, Table S4 | `tables/table1_comparison.md`, `tables/tableS4_comparison.md` (by hand); `python tables/table1_render.py` (Word copy of Table 1) | seconds |
| Figure S1 | `python figures/figS1_runs.py`; `python figures/figS1_gallery.py` | about 5 min; seconds |
| Table S3, Figure S4 | `python tables/tableS3_runs.py`; `python tables/tableS3_batches.py`; `python tables/tableS3_batches.py gpu`; `python checks/spheroid_members.py` (the failed member, S9); `python tables/tableS3_performance.py` | about 1.5 h; about 2 h; about 10 min; about 15 min; seconds |
| Checks (S6, S8) | `python checks/baccam2006_reproduction.py`; `python checks/lorz2015_reproduction.py`; `python checks/spheroid_tolerance.py`; `python checks/spheroid_gradients_vs_fd.py`; `python checks/spheroid_grids.py`; `python checks/spheroid_cells.py`; `python checks/geometry_effectiveness.py` (S5) | under 1 min; about 2 min; a few minutes; about 15 min; about 30 min on 9 cores; about 10 min on 18 cores; seconds |

The spheroid scripts have a `--quick` mode on a 20 × 50 grid, for trying the scripts: it needs about 20 GB instead of 80 GB for the derivatives, keeps every ranking of the schedules, and is within 9% of the paper’s grid for a saturable kill but up to 24% for the linear kill (S8). The tutorials behind Table S2 and Figure S1 are taken from the source distribution of the installed TenQSP release on PyPI, so the checks are those of the cited release. Timings are wall-clock and depend on the machine and its load. The results of Table S3 record the versions and the machine’s load when they were made, and those of the checks added in this revision record the versions; `requirements.txt` pins TenQSP and TenQSP-fit, and `requirements-lock.txt` every package of the environment that made the results.

---

### References for the supplement

References cited only in the supplement, in order of first citation (AMA); those also cited in the main text are numbered there. Keys in brackets match the author–year citations of this draft.

1. [van Leer 1974] van Leer B. Towards the ultimate conservative difference scheme. II. Monotonicity and conservation combined in a second-order scheme. J Comput Phys. 1974;14(4):361-370. doi:10.1016/0021-9991(74)90019-9

2. [Shampine & Reichelt 1997] Shampine LF, Reichelt MW. The MATLAB ODE suite. SIAM J Sci Comput. 1997;18(1):1-22. doi:10.1137/S1064827594276424
3. [Hairer, Nørsett & Wanner 1993] Hairer E, Nørsett SP, Wanner G. Solving Ordinary Differential Equations I: Nonstiff Problems. 2nd ed. Springer; 1993. doi:10.1007/978-3-540-78862-1
4. [Willmann et al. 2003] Willmann S, Schmitt W, Keldenich J, Dressman JB. A physiologic model for simulating gastrointestinal flow and drug absorption in rats. Pharm Res. 2003;20(11):1766-1771. doi:10.1023/B:PHAM.0000003373.72652.c0
5. [Willmann et al. 2004] Willmann S, Schmitt W, Keldenich J, Lippert J, Dressman JB. A physiological model for the estimation of the fraction dose absorbed in humans. J Med Chem. 2004;47(16):4022-4031. doi:10.1021/jm030999b
6. [Yu & Amidon 1999] Yu LX, Amidon GL. A compartmental absorption and transit model for estimating oral drug absorption. Int J Pharm. 1999;186(2):119-125. doi:10.1016/S0378-5173(99)00147-7
7. [Roberts & Rowland 1986] Roberts MS, Rowland M. A dispersion model of hepatic elimination: 1. Formulation of the model and bolus considerations. J Pharmacokinet Biopharm. 1986;14(3):227-260. doi:10.1007/BF01106706
8. [Nelson et al. 2004] Nelson PW, Gilchrist MA, Coombs D, Hyman JM, Perelson AS. An age-structured model of HIV infection that allows for variations in the production rate of viral particles and the death rate of productively infected cells. Math Biosci Eng. 2004;1(2):267-288. doi:10.3934/mbe.2004.1.267
9. [Rong et al. 2007] Rong L, Feng Z, Perelson AS. Mathematical analysis of age-structured HIV-1 dynamics with combination antiretroviral therapy. SIAM J Appl Math. 2007;67(3):731-756. doi:10.1137/060663945
10. [Nielsen et al. 2007] Nielsen EI, Viberg A, Löwdin E, Cars O, Karlsson MO, Sandström M. Semimechanistic pharmacokinetic/pharmacodynamic model for assessment of activity of antibacterial agents from time-kill curve experiments. Antimicrob Agents Chemother. 2007;51(1):128-136. doi:10.1128/AAC.00604-06
11. [Stewart 1996] Stewart PS. Theoretical aspects of antibiotic diffusion into microbial biofilms. Antimicrob Agents Chemother. 1996;40(11):2517-2522. doi:10.1128/AAC.40.11.2517
12. [Crank 1975] Crank J. The Mathematics of Diffusion. 2nd ed. Clarendon Press; 1975.
13. [Yin & McCaskill 1992] Yin J, McCaskill JS. Replication of viruses in a growing plaque: a reaction-diffusion model. Biophys J. 1992;61(6):1540-1549. doi:10.1016/S0006-3495(92)81958-6

14. [Fort & Méndez 2002] Fort J, Méndez V. Time-delayed spread of viruses in growing plaques. Phys Rev Lett. 2002;89(17):178101. doi:10.1103/PhysRevLett.89.178101
15. [Chisholm et al. 2015] Chisholm RH, Lorenzi T, Lorz A, et al. Emergence of drug tolerance in cancer cell populations: an evolutionary outcome of selection, nongenetic instability, and stress-induced adaptation. Cancer Res. 2015;75(6):930-939. doi:10.1158/0008-5472.CAN-14-2103
16. [Bramson 1983] Bramson M. Convergence of solutions of the Kolmogorov equation to travelling waves. Mem Am Math Soc. 1983;44(285):iv+190. doi:10.1090/memo/0285
17. [Brown et al. 1997] Brown RP, Delp MD, Lindstedt SL, Rhomberg LR, Beliles RP. Physiological parameter values for physiologically based pharmacokinetic models. Toxicol Ind Health. 1997;13(4):407-484. doi:10.1177/074823379701300401

#### Table S4: Table 1 in detail

**Table S4. Detailed comparison of tool features.** From each tool’s documentation; bracketed numbers are the sources listed below; “not documented” means not found in the documentation, not known to be absent. Julia: DifferentialEquations.jl with MethodOfLines.jl. Table 1 condenses this table.

| | NONMEM | Monolix | nlmixr2 / rxode2 | Stan / Torsten | FiPy | py-pde | Julia | TenQSP + TenQSP-fit |
|---|---|---|---|---|---|---|---|---|
| Equations over an axis (age, maturation, depth, trait): PDEs | by hand: the user writes the method-of-lines ODEs; templates (DOPDE, DOEXPAND) help [1, 2] | by hand: the user writes the method-of-lines ODEs (no PDE construct documented) [4]; a research extension exists [7] | by hand (no PDE construct documented) [10] | by hand (no PDE construct documented) [15] | yes (finite volumes) [17] | yes (finite differences, method of lines) [19] | yes (symbolic PDEs, discretized automatically) [20] | yes (finite volumes, written as in a paper) |
| Delays | DDE solvers; distributed delays and transit chains by `ddexpand` [2, 3] | `delay()`, constant delays (estimable); transit absorption [4] | `delay()`, transit and lag functions [11] | no DDE solver documented [16] | not documented | not documented | DDE solvers [21] | as an axis: a fixed delay by transport (`sharp`, which approaches a pure delay as cells are added), a distributed delay by a chain of transit compartments or by transport with spread; dose lags; no DDE solver |
| Pharmacometric dosing and data | yes (the reference data format) [2] | yes [4] | yes, NONMEM conventions [12] | yes, NONMEM-style events (Torsten) [13] | no | no | through callbacks [22] | boluses, infusions, regimens, lags, bioavailability; NONMEM-style data in TenQSP-fit, which refuses records it would read differently (steady-state doses, resets) |
| Compartments and fields in one model | by hand [1] | by hand | by hand | by hand | not documented | not documented | partly (connectors join a discretized PDE to lumped parts) [23] | yes |
| Conservation ledger | not documented | not documented | not documented | not documented | not documented | not documented | not documented | yes, for every model |
| Derivatives of the solution (not finite differences) | sensitivities to the random effects; finite differences for the fixed effects unless `FAST` (all MU-referenced) [2, 5, 6] | not documented (standard errors by linearization or stochastic approximation) [8, 9] | forward sensitivity equations; outer gradient by finite differences unless `fast=TRUE` [10, 14] | yes (automatic differentiation; forward and adjoint sensitivities) [15] | not documented | not documented | yes (forward, adjoint, automatic differentiation) [24] | yes (JAX: forward mode, or reverse by replay) |
| Population estimation | yes (FO, FOCE, Laplace, SAEM, IMP, Bayes) [2] | yes (SAEM) [8] | yes (FOCEi, SAEM and others) [14, 25] | yes (full Bayes) [13, 26] | no | no | not in these packages (Pumas is proprietary) | yes (FOCE-I; Bayes by NUTS); SAEM and importance sampling planned |

| | | | | | | | | |
|---|---|---|---|---|---|---|---|---|
| | | | | | | | [27] | |
| Open source | no [28] | no (free academic license) [29] | yes, GPL-3 [30] | yes, BSD-3 [31] | yes, NIST terms [32] | yes, MIT [31] | yes, MIT [31] | yes, Apache-2.0 |
| Batches on a GPU | not documented (MPI across subjects) [2] | not documented (threads, clusters) [33] | not documented (threads across subjects) [10] | partly (OpenCL for some functions; MPI group solvers) [34, 35] | partly (GPU linear solver) [18] | not documented [19] | yes [36] | yes (JAX; Table S3) |

**Not in the table** (no column: they do not target the same problem, or document too little of it). Pumas: proprietary; population estimation on DifferentialEquations.jl, documented for ODE, DDE and SDE models; PDEs not documented [27, 37]. SimBiology (MATLAB): ODE models with population estimation (`sbiofitmixed`: nlmefit, nlmefitsa); PDEs not documented [38]. PK-Sim and MoBi (Open Systems Pharmacology): open-source PBPK, organs with their vascular, interstitial and cellular spaces as a fixed structure, population simulation, and parameter identification through an R package [39]. Virtual Cell: open-source reaction-diffusion in cell geometries by finite volumes; its parameter estimation (COPASI) is for non-spatial models [40]. PhysiCell (with BioFVM) and Chaste: open-source agent-based and continuum tissue simulators; no pharmacometric data or population estimation documented [41, 42].

#### Sources of Table S4

Cited in the cells of Table S4 (tenqsp-paper/tables/tableS4_comparison.md); web pages accessed November 23, 2026.

23, 2026. https://monolixsuite.slp-software.com/getting-started/2024R1/licencing

30. Fidler M, et al. rxode2: facilities for simulating from ODE-based models. Version 5.1.8. The Comprehensive R Archive Network (CRAN). Published October 13, 2026. Accessed November 23, 2026. https://cran.r-project.org/package=rxode2. Fidler M, et al. nlmixr2est: nonlinear mixed effects models in population PK/PD, estimation routines. Version 7.2.1. The Comprehensive R Archive Network (CRAN). Published October 14, 2026. Accessed November 23, 2026. https://cran.r-project.org/package=nlmixr2est
31. GitHub. Repository license metadata: stan-dev/stan (BSD-3-Clause), https://github.com/stan-dev/stan; metrumresearchgroup/Torsten (BSD-3-Clause), https://github.com/metrumresearchgroup/Torsten; zwicker-group/py-pde (MIT), https://github.com/zwicker-group/py-pde; SciML/DifferentialEquations.jl (MIT “Expat”, LICENSE.md), https://github.com/SciML/DifferentialEquations.jl; SciML/MethodOfLines.jl (MIT), https://github.com/SciML/MethodOfLines.jl; SciML/SciMLSensitivity.jl (MIT “Expat”, LICENSE.md), https://github.com/SciML/SciMLSensitivity.jl; SciML/DiffEqGPU.jl (MIT), https://github.com/SciML/DiffEqGPU.jl. Accessed November 23, 2026.
32. National Institute of Standards and Technology. Terms of use (LICENSE.rst). FiPy source repository, GitHub. Accessed November 23, 2026. https://github.com/usnistgov/fipy/blob/master/LICENSE.rst
33. Lixoft (Simulations Plus). Running through command line. MonolixSuite Documentation: Monolix. Version 2024R1. Accessed November 23, 2026. https://monolixsuite.slp-software.com/monolix/2024R1/running-through-command-line
34. Stan Development Team. Parallelization. CmdStan User’s Guide. Version 2.40. Accessed November 23, 2026. https://mc-stan.org/docs/cmdstan-guide/parallelization.html
35. Metrum Research Group. General ODE-based population model function. Torsten documentation. Accessed November 23, 2026. https://metrumresearchgroup.github.io/Torsten/function/ode-pop/
36. SciML. DiffEqGPU: massively data-parallel GPU solving of ODEs. DiffEqGPU.jl documentation. Accessed November 23, 2026. https://docs.sciml.ai/DiffEqGPU/stable/
37. PumasAI. Analytical solutions and differential equations. Pumas documentation. Accessed November 23, 2026. https://docs.pumas.ai/stable/model_components/dynamical_types/
38. The MathWorks, Inc. sbiofitmixed: fit nonlinear mixed-effects model. SimBiology documentation. Release R2026b. Accessed November 23, 2026. https://www.mathworks.com/help/simbio/ref/sbiofitmixed.html. The MathWorks, Inc. Nonlinear mixed-effects modeling. SimBiology documentation. Release R2026b. Accessed November 23, 2026.

https://www.mathworks.com/help/simbio/nonlinear-mixed-effects-estimation-simbiology.html

39. Open Systems Pharmacology. Open Systems Pharmacology Suite documentation. Accessed November 23, 2026. https://docs.open-systems-pharmacology.org/. Open Systems Pharmacology. Open Systems Pharmacology Suite setup (Open-Systems-Pharmacology/Suite). GitHub. Accessed November 23, 2026. https://github.com/Open-Systems-Pharmacology/Suite. Open Systems Pharmacology. ospsuite.parameteridentification: Open Systems Pharmacology parameter identification package. Accessed November 23, 2026. https://www.open-systems-pharmacology.org/OSPSuite.ParameterIdentification/
40. Virtual Cell. Parameter estimation overview. Virtual Cell help. Accessed November 23, 2026. https://vcell.org/webstart/Rel/user_docs/VCell_Help/topics/ch_3/BioModelApplications/ParameterEstimation/PEOverview.html. Virtual Cell. How to use parameter estimation in Virtual Cell. Virtual Cell help. Accessed November 23, 2026. https://vcell.org/webstart/Rel/user_docs/VCell_Help/topics/ch_3/BioModelApplications/ParameterEstimation/parameterEstimationUsage.html
41. Ghaffarizadeh A, Heiland R, Friedman SH, Mumenthaler SM, Macklin P. PhysiCell: an open source physics-based cell simulator for 3-D multicellular systems. PLoS Comput Biol. 2018;14(2):e1005991. doi:10.1371/journal.pcbi.1005991
42. Cooper F, Baker R, Bernabeu M, et al. Chaste: Cancer, Heart and Soft Tissue Environment. J Open Source Softw. 2020;5(47):1848. doi:10.21105/joss.01848
