## Supplementary material for "TenQSP: verified, differentiable, structured-population PDE models for pharmacometrics and quantitative systems pharmacology": Model code: README.txt

TenQSP model files (.tq) of the case studies, as printed in Supplement S8.
Run with TenQSP 0.9.1 (pip install tenqsp==0.9.1); the scripts that run them,
and the stored results, are in the tenqsp-paper repository (see Data and Code
Availability in the manuscript).
